# HCN channels contribute to activity-dependent plasticity of electrical synapses between primary afferents

**DOI:** 10.64898/2026.12.14.774009

**Authors:** Federico Davoine, Antonella Dapino, Sebastián Curti

**Affiliations:** Instituto de Ingeniería Eléctrica, Facultad de Ingeniería, Universidad de la República, Montevideo 11600, Uruguay; Laboratorio de Neurofisiología Celular, Unidad Académica de Fisiología, Facultad de Medicina, Universidad de la República, Montevideo 11800, Uruguay

## Abstract

Electrical synapses, mediated by gap junctions, provide direct current flow between neurons and sustain network synchronization, coincidence detection and rhythm generation. Their strength is often heterogeneous within neuronal populations and is subject to modulation by neurotransmitters, neuromodulators and neuronal activity. However, how physiologically relevant activity patterns regulate electrical synapses in mammalian circuits, and the signaling pathways involved, remain poorly understood. Here, using the mesencephalic trigeminal (MesV) nucleus of mice of either sex, a brainstem structure in which primary sensory afferents are electrically coupled through somatic gap junctions, we show that in vivo-like patterns of repetitive activity induce robust depression of gap junctional conductance (Gj). This modulation involves both Ca²⁺-dependent and Ca²⁺-independent mechanisms. The Ca²⁺-independent component involves functional interaction between HCN channels and the Na⁺/K⁺-ATPase and is associated with increased intracellular free Mg²⁺, which may promote gap junction channel closure. These findings provide the first evidence that activity-dependent plasticity of electrical synapses may involve changes in intracellular free Mg²⁺. Thus, ongoing neuronal activity can dynamically reconfigure the functional connectivity of electrically coupled networks. Because electrical synapses in MesV neurons, as in other parvalbumin-expressing populations such as neocortical interneurons, play important roles in neuronal circuit function, the modulation described here is likely to influence information processing in these networks.

## INTRODUCTION

Electrical synaptic transmission represents a ubiquitous form of communication between neurons that, together with chemical synapses, shapes neural circuit dynamics and information flow. These contacts are supported by gap junctions, aggregates of intercellular channels formed by the docking of two hemichannels (connexons), each composed of six connexin (Cx) subunits arranged around a central pore (Harris, 2001). In the mammalian brain electrical synapses are predominantly formed by Cx36-containing gap junctions (Condorelli *et al*., 1998). By providing low-resistance pathways for direct current flow between neurons, electrical synapses support a wide range of circuit operations. In addition to promoting synchronization of neuronal populations, they can contribute to desynchronization, coincidence detection, oscillatory activity, rhythm generation, and enhancement of signal-to-noise ratio (Bennett & Zukin, 2004; Connors, 2017; Alcamí & Pereda, 2019; Trenholm & Awatramani, 2019; Curti *et al*., 2022). Conversely, abnormal electrical coupling has been implicated in neurological disorders such as epilepsy, highlighting the importance of understanding the mechanisms that regulate electrical synaptic transmission under both physiological and pathological conditions (Perez Velazquez & Carlen, 2000; Gajda *et al*., 2003; Nemani & Binder, 2005; Mylvaganam *et al*., 2014).

A remarkable feature of electrical synaptic transmission is the large variability in coupling strength observed within neuronal networks (Pereda, 2016). Electrical coupling between neurons of the same population often spans a broad range of values, and individual neurons may exhibit markedly different coupling strengths with distinct partners, as reported in cerebellar Golgi cells (Vervaeke *et al*., 2010), neurons of the inferior olive (Hoge *et al*., 2011), and mesencephalic trigeminal (MesV) neurons (Curti *et al*., 2012). Such heterogeneity is thought to have important consequences for network dynamics and strongly suggests that gap junctions are subject to continuous regulatory control (Vervaeke *et al*., 2010). Indeed, numerous studies have shown that electrical synapses can be modulated by neurotransmitters and neuromodulators through diverse intracellular signaling pathways (Lasater & Dowling, 1985; DeVries & Schwartz, 1989; McMahon *et al*., 1989; Yang *et al*., 1990; Pereda *et al*., 1992; Hatton & Yang, 1996; Smith & Pereda, 2003; Landisman & Connors, 2005; Cachope *et al*., 2007; Zsiros & Maccaferri, 2008; Mathy *et al*., 2014; Turecek *et al*., 2014; Wang *et al*., 2015). In addition, repetitive neuronal activity can induce plastic changes in electrical coupling, frequently through mechanisms involving intracellular Ca²⁺ signaling (Haas *et al*., 2011; Dargaei *et al*., 2015; Sevetson *et al*., 2017; Welzel & Schuster, 2018; Fricker *et al*., 2020). Nevertheless, relatively little is known about how physiologically relevant patterns of activity regulate electrical synapses in mammalian circuits, or whether signaling pathways other than those involving Ca²⁺ contribute to this process.

To address these questions, we employed the MesV nucleus, a brainstem structure composed of parvalbumin-expressing primary sensory afferents whose somata are electrically coupled through Cx36-containing gap junctions (Weinberg, 1928; Gottlieb *et al*., 1984; Wakisaka *et al*., 1996; Curti *et al*., 2012). Electrical coupling between MesV neurons exhibits a remarkable degree of heterogeneity (Curti *et al*., 2012), suggesting that the underlying gap junctions are subject to dynamic regulation. Moreover, previous studies have shown that electrical synapses in this nucleus contribute to synchronization (Curti *et al*., 2012), lateral excitation (Dapino *et al*., 2023) and coincidence detection (Davoine & Curti, 2019; Dapino & Curti, 2026), highlighting their relevance for sensory processing. Here, we investigated whether physiologically relevant patterns of neuronal activity can modify the functional state of electrical synapses between MesV neurons and examined the cellular mechanisms underlying such modulation. In particular, we sought to determine the contribution of intracellular Ca²⁺ signaling and to explore the possibility that activity-dependent changes in cellular metabolism and ionic homeostasis participate in the regulation of gap junctional conductance. By addressing these questions, this study provides new insights into the mechanisms through which ongoing neuronal activity may dynamically regulate electrical synaptic transmission and reconfigure networks of electrically coupled neurons.

## MATERIALS AND METHODS

### Animals

Mice C57/BL (age P11-P21), of either sex, were obtained from the university animal facility (Unidad de Reactivos para Biomodelos de Experimentación, Facultad de Medicina), accredited by the university authorities (CHEA, Comisión Honoraria de Experimentation Animal). All animal care and experimental procedures were performed under the national guidelines and legislation, with minimization of the number of animals used. Experimental protocol (N° 070151-000052-22) was approved by the School of Medicine ethics committee (CEUA, Comisión de Ética en el Uso de Animales) and national animal regulation authorities (CNEA, Comisión Nacional de Experimentación Animal).

### Slice preparation and electrophysiological recordings

Mice were decapitated without anesthesia, and the brains were rapidly removed. Transverse brainstem slices (180-200 µm thick) were prepared using a vibratome (DSK DTK-1000) while submerged in an ice-cold sucrose-based slicing solution containing (in mM): 248 sucrose, 26 NaHCO₃, 10 glucose, 2.69 KCl, 2 MgSO₄, 1.25 NaH₂PO₄, 1 CaCl₂, 0.35 ascorbic acid, and 0.3 pyruvic acid. Slices were then transferred to an incubation chamber containing artificial cerebrospinal fluid (aCSF) composed of (in mM): 124 NaCl, 26 NaHCO₃, 10 glucose, 2.69 KCl, 2 MgSO₄, 2 CaCl₂, and 1.25 KH₂PO₄, and incubated at 34°C for 30 min. Subsequently, slices were maintained at room temperature in aCSF until use. Both slicing and aCSF solutions were continuously bubbled with carbogen (95% O₂, 5% CO₂) to maintain pH at ∼7.4. For recordings, slices were transferred to a chamber mounted on the stage of an upright microscope (E600; Nikon Eclipse FN1) and continuously perfused with aCSF at a rate of 2 ml/min. Whole-cell patch-clamp recordings were performed under visual guidance using infrared differential interference contrast (IR-DIC) optics and a CMOS camera (ThorLabs). MesV neurons were identified based on their anatomical location as well as their characteristic morphological and electrophysiological properties (Curti *et al*., 2012). Recording pipettes were pulled from borosilicate glass (AM-Systems or World Precision Instruments) and had resistances of 3–6 MΩ when filled with an intracellular solution containing (in mM): 148 K-gluconate, 10 HEPES, 4 Na₂-ATP, 3 MgCl₂, 0.3 Na-GTP, and 0.2 EGTA (pH ∼7.2). For the study of electrical synaptic transmission, simultaneous whole-cell recordings were obtained from pairs of MesV neurons at the soma. Seal resistance exceeded 1 GΩ before rupturing the membrane, and pipette capacitance was compensated prior to transitioning from the cell-attached to the whole-cell configuration. Recordings were obtained using a Multiclamp 700B amplifier (Molecular Devices) and low-pass filtered at 5 kHz. Signals were acquired via an analog-to-digital converter (NI USB-6221; National Instruments) controlled by AxoGraph software (version 1.8) at sampling rate of 10 - 40 kHz depending on the experimental protocol.

In current-clamp mode, voltage drops across the pipette resistance were compensated using bridge balance. In voltage-clamp mode, membrane capacitance and series resistance (4 - 8 MΩ) were continuously monitored and compensated by up to 80%. Unless otherwise stated, recordings were performed at a constant temperature of 25°C. A subset of experiments dedicated to junctional conductance measurements (Gj; see below) under control conditions (included in Fig. 1G) was performed at temperatures different from 25°C. In these cases, Gj values were corrected using a Q₁₀ of 2.04, based on our characterization of the temperature dependence of Gj in MesV neurons (unpublished observations).

**Figure 1.**
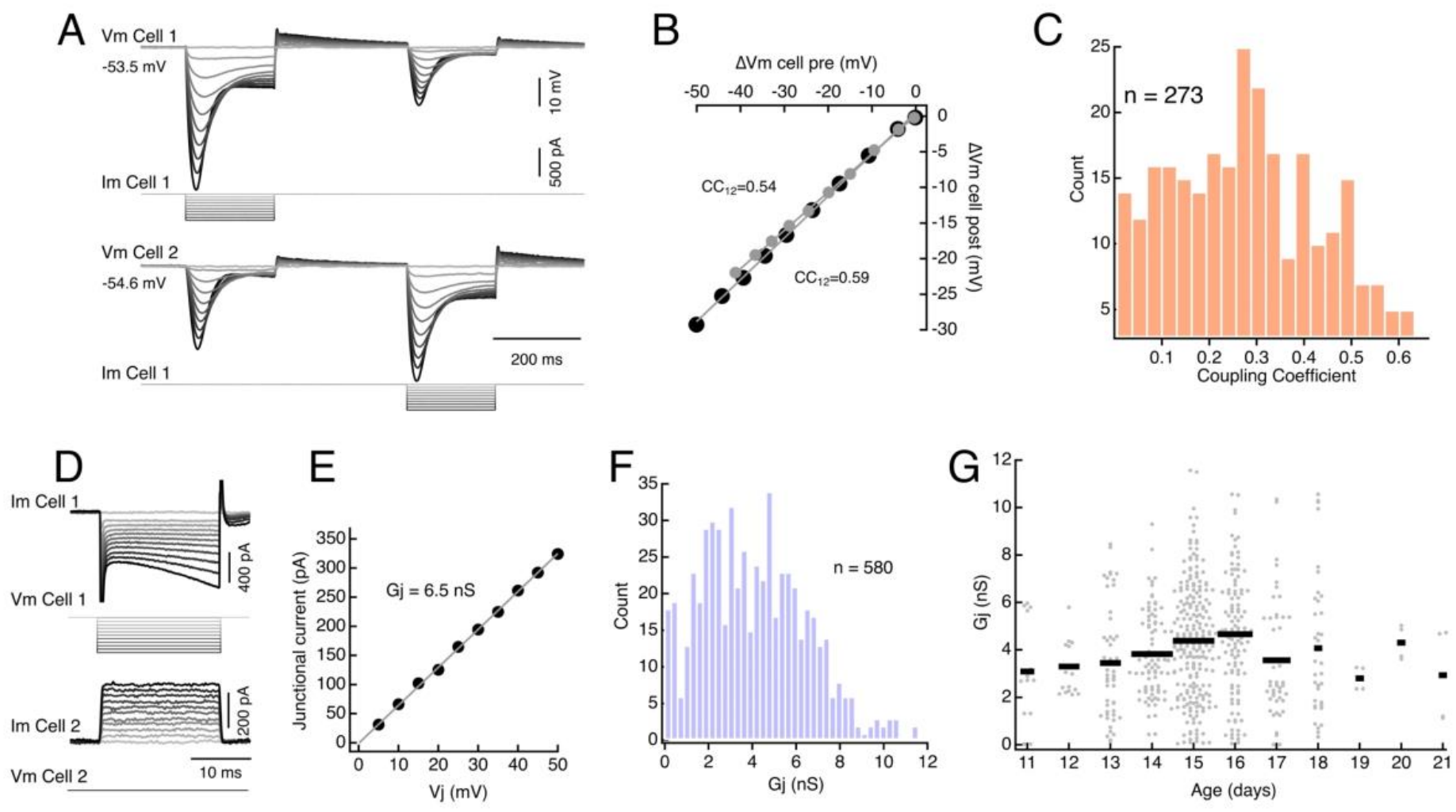
Gap junctions between MesV neurons display a substantial heterogeneity of functional states. **(A)** Injection of a series of hyperpolarizing current pulses (Im Cell 1 and Im Cell 2) of increasing intensity, alternately applied to each cell in a coupled pair, evoked corresponding voltage responses in both the injected and the coupled cell (Vm Cell 1 and Vm Cell 2). **(B)** From the recordings shown in (A), the coupling coefficient (CC) was estimated by plotting the amplitude of voltage changes in the postsynaptic cell (ΔVm post, ordinate) as a function of voltage changes in the presynaptic cell (ΔVm pre, abscissa). Black symbols indicate transmission from Cell 1 to Cell 2, and grey symbols transmission in the opposite direction. Each dataset was fitted with a linear function, and slope values representing CC are indicated. **(C)** Histogram showing the distribution of CC values measured across the recorded pairs in both directions (n = 273 directions, 147 pairs, N = 79 animals). **(D)** Membrane current recordings from a pair of electrically coupled MesV neurons (Im Cell 1 and Im Cell 2) during a series of hyperpolarizing voltage steps of increasing magnitude in one cell (Vm Cell 1), while the other cell (Vm Cell 2) was held at constant voltage (−55 mV). Currents recorded in the non-stepped cell represent junctional currents. **(E)** From the recordings shown in (D), gap junction conductance (Gj) was estimated by plotting junctional current (ordinate) versus transjunctional voltage (Vj, abscissa). Data were fitted with a linear function, and the slope value representing Gj is indicated. **(F)** Histogram showing the distribution of Gj values measured across the recorded pairs in both directions (n = 580 directions, 290 pairs, N = 133 animals). **(G)** Plot of Gj values as a function of animal age. Grey symbols represent individual measurements; horizontal bars indicate population averages (11 days, n = 14; 12 days, n = 16; 13 days, n = 50; 14 days, n = 78; 15 days, n = 220; 16 days, n = 112; 17 days, n = 44; 18 days, n = 36; 19 days, n = 4; 20 days, n = 4; 21 days, n = 4 directions).

**Supplementary Figure 1.**
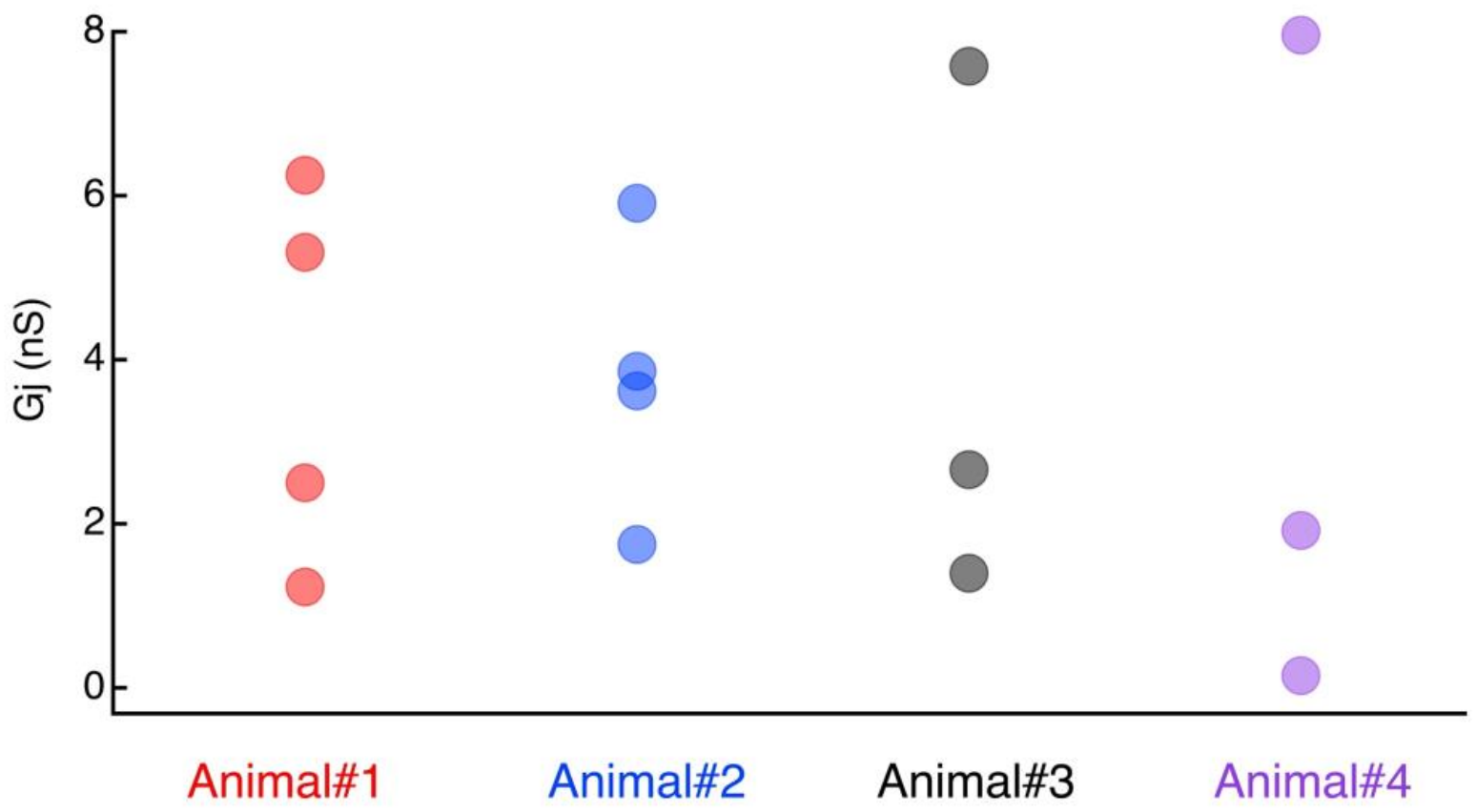
Gj varied widely within individual animals. Plots of Gj values in one direction of several MesV neuron pairs recorded in four different animals.

### Pharmacology

Pharmacological agents were applied either by bath perfusion or by inclusion in the pipette solution, as indicated. In experiments in which extracellular Ca²⁺ was omitted (0 Ca²⁺ aCSF), Ca²⁺ was equimolarly replaced with Mg²⁺.

### Coupling coefficient (CC) measurement

During simultaneous current clamp recordings of pairs of MesV neurons, a series of hyperpolarizing current pulses from −450 to 0 pA in steps of 50 pA were applied to one neuron (presynaptic), and the voltage response in the injected neuron (Vm pre) and the coupled one (postsynaptic, Vm post) were recorded. Plots of change in Vm post as a function of the change in Vm pre, during current pulses were constructed and data was fitted by a linear function, whose slope represents the CC. Changes in Vm pre and Vm post are measured at the peak of corresponding hyperpolarizing responses. CC is reported as directions, two directions per coupled pair.

### Gap junction conductance (Gj) measurement

Gj was measured during simultaneous whole-cell voltage-clamp recordings from pairs of MesV neurons. From a holding potential of −55 mV, a series of 20 ms voltage steps of increasing amplitude (−5 mV increments) were alternately applied to each neuron, ranging from −55 to −105 mV, while the partner cell was held constant at −55 mV. The membrane current recorded in the non-stepped neuron during these voltage commands, corresponding to the junctional (synaptic) current (Ij), was quantified as the mean current over the last 19 ms of the voltage step. Plots of Ij as a function of the transjunctional voltage (Vj; defined as the membrane potential difference between the two cells during the command) were constructed, and Gj was estimated as the slope of a linear regression fitted to these data. Transjunctional voltage values were corrected offline for uncompensated series resistance as described elsewhere (Neyton & Trautmann, 1985; DeVries & Schwartz, 1989). For voltage steps applied to cell 1, Vj was calculated using the following equation:

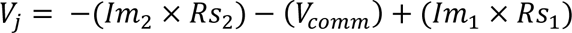

Where Rs_1_ and Rs_2_ are the uncompensated series resistances (20% of nominal values; see above) of cells 1 and 2, respectively, Im_1_ and Im_2_ are the changes in membrane current relative to pre-pulse values in the stepped (cell 1) and non-stepped cells respectively, and V_comm_ is the applied command voltage difference between cells. Gap junction conductance values are reported for both directions, yielding two Gj measurements per coupled neuronal pair. Only pairs in which both neurons at −55 mV had holding currents smaller than −1 nA were included in this study.

### Fluorometry and Image Processing

Fluorescence imaging experiments were performed using a Nikon Eclipse FN1 microscope equipped with a 40× water-immersion objective (NA 0.8), a CMOS camera (CS895MU, Thorlabs) and an LED illumination system (pE-300; CoolLED; 450 nm, 25% output). Epifluorescence signals were collected through a standard filter set (excitation: 465–495 nm; emission: 515–555 nm; dichroic: 505 nm). LED illumination and camera exposure (both 1 ms) were synchronized via an external digital output generated in Axograph 1.8, and camera exposure timing was independently monitored. Basal fluorescence (F₀) was determined by delivering 10 light flashes (1 ms duration, 60 ms inter-flash interval) immediately preceding voltage command protocols. Fluorescence signals associated with intracellular Ca²⁺ or Mg²⁺ concentrations were measured either during single trains of the activity-like protocol or across the full protocol consisting of 25 repeated trains. Each train comprised a series of voltage steps from −90 mV to 0 mV (10 ms duration, 50 ms inter-pulse interval; Fig. 3 B, C). For Ca²⁺ or Mg²⁺ measurements during single trains, LED flashes (1 ms) and camera acquisition (1 ms exposure) were delivered synchronously during the final millisecond of each voltage pulse (Fig. 6 C). To monitor fluorescence throughout the entire protocol while minimizing photodamage, fluorescence measurements were obtained using 10 LED flashes and camera acquisitions (1 ms duration, 60 ms interval) delivered immediately before and after each train (Fig. 6 D). Images were acquired using ThorCam software (Thorlabs) and processed offline using FIJI (ImageJ). Under the 40× objective, the field of view was restricted such that the recorded neuron was centered and occupied approximately 20–30% of the image area. A region of interest (ROI) encompassing the soma (typically ovoid in shape) and a background region corresponding to the remaining field were defined. In rare cases where small cell displacements occurred during the activity-like protocol (∼12 min), the ROI was reduced to a stable subregion of the soma present throughout the recording, with a correspondingly sized background region devoid of cellular signal. For each frame, mean grayscale intensity values were calculated for both the ROI and background. Using IGOR Pro 5 (WaveMetrics), background fluorescence was subtracted from the ROI signal on a frame-by-frame basis, and fluorescence changes as a function of time (t) were expressed as (F_t_ − F₀)/F₀ or ΔF/F₀, where F₀ corresponds to the mean fluorescence of the first 10 frames preceding each protocol, and F_t_ represents fluorescence values from subsequent frames. For Ca²⁺ imaging, recording pipettes were filled with the intracellular solution (see above) containing Fluo-4 pentapotassium salt (50 µM; Invitrogen) and ascorbic acid (3 mM; Biopack) to reduce phototoxicity (Icha *et al*., 2017). For Mg²⁺ imaging, the intracellular solution contained MagFluo-4 tetrapotassium salt (50 µM; Biotium) and ascorbic acid (3 mM). Because MagFluo-4 binds both Mg²⁺ and Ca²⁺, with higher affinity for Ca²⁺ (K_d_ Ca²⁺ = 22 µM; K_d_ Mg²⁺ = 4.7 mM), the fast Ca²⁺ chelator 1,2-bis(2-aminophenoxy)ethane-N,N,N′,N′-tetraacetic acid (BAPTA; 10 mM; Sigma; Kd Ca²⁺: 160 – 700 nM) was included in the pipette solution to isolate Mg²⁺-dependent fluorescence signals (Fig. S4). Under these conditions, no significant changes in the electrophysiological properties of MesV neurons were observed.

### Data analysis

Electrophysiological data were analyzed by using IgorPro7 (WaveMetrics) and Python scientific development environment Spyder (libraries: Axographio, Lmfit, Matplotlib, Numpy, Pandas, Scipy, and Stfio). Results were expressed as average value ± standard deviation [SD]. The significance of quantitative data was determined by using IgorPro7 statistical analysis. Statistical significance between two groups was assessed by using Student’s t-test unless otherwise noted. Comparison between more than two groups were performed using a one-way analysis of variance (ANOVA, by using the online calculator: https://www.socscistatistics.com). When the ANOVA showed a significant effect, pairwise post-hoc comparisons were performed using the Tukey’s honestly significant difference (HSD). Statistical significance in figures is denoted using asterisk notation as follows: p <0.05 (*), p <0.01 (**), p <0.001 (***), and p <0.0001 (****).

## RESULTS

### Gap junctions between MesV neurons exhibit a wide range of functional states

Previous studies have shown that the strength of electrical transmission between MesV neurons is highly heterogeneous, suggesting that the underlying gap junctions are subject to regulatory control (Curti *et al*., 2012; Dapino *et al*., 2023). To confirm and further characterize this heterogeneity, we performed simultaneous whole-cell current-clamp recordings from pairs of MesV neurons. Hyperpolarizing current steps (from 0 to −450 pA in increments of 50 pA) were alternately injected into each neuron while membrane potential responses were recorded in both cells (**Fig. 1 A**). Coupling strength was quantified by calculating the coupling coefficient (CC), defined as the slope of the relationship between the maximal voltage deflection in the non-injected (postsynaptic) neuron and that in the injected (presynaptic) neuron (**Fig. 1 B**; see Materials and Methods). Across all tested directions, CC values averaged 0.28 ± 0.16 [SD] (n = 273 directions, N = 79 animals) and spanned nearly three orders of magnitude, ranging from 0.005 to 0.665 (**Fig. 1 C**). Variability in CC may arise from differences in gap junctional conductance (Gj), postsynaptic membrane resistance, or both, as these parameters jointly determine electrical coupling strength (Bennett, 1966; Curti & O’Brien, 2016). To directly assess the contribution of Gj to the observed heterogeneity, we measured it using voltage-clamp recordings from electrically coupled neuron pairs. In contrast to most neuronal types, MesV neurons exhibit structural and connectivity features that minimize space-clamp errors, including the somatic localization of gap junctions, their near-spherical geometry, and their predominant organization into pairs (Curti *et al*., 2012). These properties enable accurate control of the transjunctional voltage and, consequently, a reliable measurement of the conductance of these intercellular contacts. Accordingly, step voltage commands were applied to one neuron while the membrane potential of the coupled neuron was held constant, and membrane currents were recorded simultaneously in both cells (**Fig. 1 D**). The membrane current in the non-stepped cell, corresponding to the junctional current, was measured and plotted as a function of the transjunctional voltage difference between the two neurons. Linear fits to these relationships yielded Gj values (**Fig. 1 E**; see Materials and Methods). Gj spanned three order of magnitude, ranging from 0.01 to 11.57 nS, with a mean value of 4.1 ± 2.37 nS [SD] (n = 580 directions, N = 133 animals) (**Fig. 1 F**). In contrast, input resistance across the population of MesV neurons exhibited substantially less variability, spanning a six-fold range (36.9 to 254.5 MΩ; mean, 118.4 ± 38.4 MΩ, n = 325 cells, N = 93 animals). When data were segregated by animal age, Gj values remained highly variable and showed no clear age-dependent trend within the examined range (**Fig. 1 G**). Notably, Gj also varied widely among neuron pairs within individual animals (**Fig. S1**). Together, these results indicate that the broad variability in electrical coupling strength among MesV neurons is primarily associated with pronounced heterogeneity in gap junctional conductance. This diversity suggests that electrical synapses between MesV neurons exist in multiple functional states, consistent with strong regulatory control of intercellular conductance.

### Gap junctions between MesV neurons exhibit activity-dependent modulation

Intercellular contacts formed by gap junctions are dynamically regulated by the action of a variety of neurotransmitters and neuromodulators (Pereda *et al*., 2013), as well as by activity-dependent mechanisms (Haas *et al*., 2011; Dargaei *et al*., 2015; Sevetson *et al*., 2017; Welzel & Schuster, 2018; Fricker *et al*., 2020). In addition, MesV neurons provide critical sensory input to the masticatory central pattern generator (CPG) (Morquette *et al*., 2012; Toyoda, 2026) and exhibit rhythmic activity associated with jaw position during different feeding behaviors (Yamamoto *et al*., 1989). Based on this, we investigated whether the heterogeneity of gap junction functional states in the MesV nucleus could arise from activity patterns resembling those observed in vivo. To this end, pairs of electrically coupled MesV neurons were synchronously activated by injecting trains of brief current pulses (intra-train frequency: 100 Hz; train duration: 200 ms; inter-train interval: 60 ms), mimicking physiologically relevant patterns of activity (**Fig. 2 A**). Gj was monitored for 5-10 min to establish baseline stability, after which the in vivo-like stimulation protocol was applied for 12 min under current-clamp conditions. Interestingly, this protocol induced a marked reduction in Gj in both directions, followed by a partial recovery toward baseline values (**Fig. 2 B**). Across the population, Gj decreased from 2.76 ± 1.44 nS [SD] before stimulation to 2.01 ± 1.52 nS [SD] immediately after the protocol (n = 8 directions from 4 pairs, N = 3 animals; p = 8.03 × 10⁻⁵, paired two-tailed t-test) (**Fig. 2 C**). These values correspond to measurements obtained immediately before (Pre.) and after (Post.) the stimulation protocol, as indicated by the black and pink arrowheads in Fig. 2 B, respectively.

**Figure 2.**
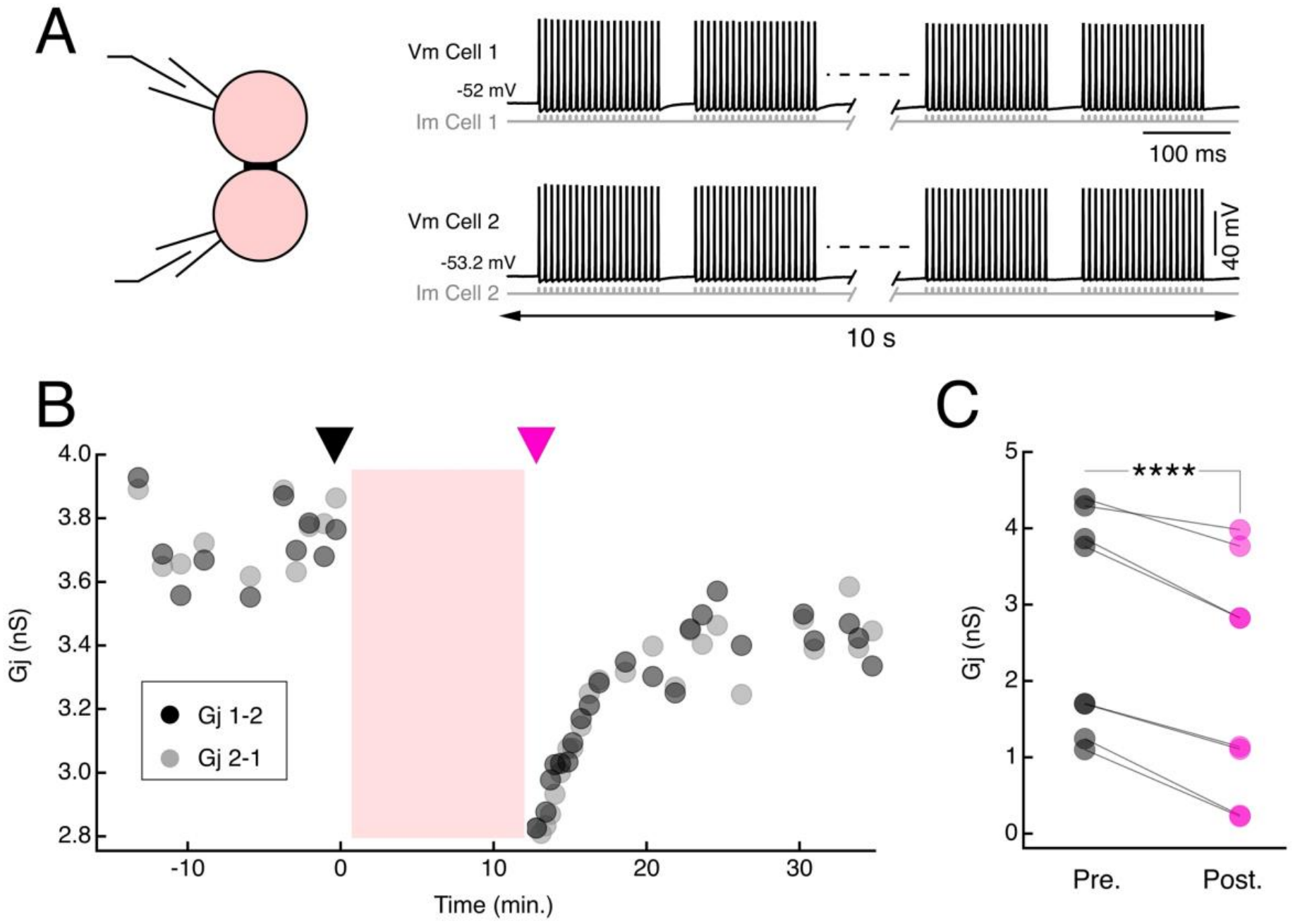
In vivo-like activation patterns of pairs of electrically coupled MesV neurons reduce gap junction conductance. **(A)** Simultaneous trains of action potentials (Vm Cell 1 and Vm Cell 2) were evoked by short current pulses (Im Cell 1 and Im Cell 2; Intratrain frequency: 100 Hz, intertrain interval: 60 ms, train duration: 200 ms) (left). Scheme of the experimental configuration (left). **(B)** Gap junction conductance (Gj) in both directions (Gj 1–2, Gj 2–1) plotted as a function of time before and after application of the in vivo-like protocol (pink area) in a representative pair of MesV neurons. **(C)** Gj values for the population of tested directions, measured before (Pre.) and after (Post.) the in vivo-like activation protocol at the time points indicated in (B) by downward arrowheads (Pre: 2.76 ± 1.44 nS [SD]; Post: 2.01 ± 1.52 nS [SD]; n = 8 directions from 4 pairs, N = 3 animals; p = 8.03 × 10⁻⁵, paired two-tailed t-test).

To further characterize this phenomenon, voltage-clamp protocols were employed to achieve tighter control of membrane potential. These protocols were designed both to mimic repetitive activation patterns and to enhance the activation of low-threshold voltage-gated calcium channels, which have been implicated in activity-dependent plasticity in thalamic nuclei (Sevetson *et al*., 2017). Accordingly, trains of voltage steps (step duration: 10 ms; intra-train frequency: 16.7 Hz; train duration: 9 s; total number of trains: 25) from −90 to 0 mV were applied simultaneously to both neurons in each coupled pair (**Fig. 3 A–C**). Consistent with the results obtained under current-clamp conditions, these voltage-clamp protocols induced a reduction in the junctional current evoked by a 50 mV hyperpolarizing step in one neuron relative to pre-protocol values (**Fig. 3 D**), indicating a decrease in gap junctional conductance. This effect is illustrated by plots of Gj as a function of time both during the activity-like protocols (**Fig. S2 A-C**) and before and after their application (**Fig. 3 E**). Population analysis of normalized Gj over time showed a reduction to ∼0.7 of baseline following the activity-like protocol (n = 40 directions, N = 19 animals), followed by a gradual recovery that was well described by a biexponential time course, with time constants of 0.18 and 9.41 min (not shown). However, Gj remained reduced (∼0.9 of pre-protocol values) at the end of the recording period (∼30 min), indicating a long-term effect (**Fig. 3 F**). Consistently, Gj values averaged 4.73 ± 1.78 nS [SD] before stimulation (Pre.), 3.54 ± 1.58 nS [SD] immediately after (Post.), and 4.2 ± 1.82 nS [SD] 20 min after the protocol (End) (n = 48 directions, N = 20 animals; Pre. vs. Post.: p = 1.99 × 10⁻²⁴; Pre. vs. End: p = 3.67 × 10⁻¹⁰, paired two-tailed t-test) (**Fig. 3 G**). On the other hand, the magnitude of this reduction was not related to baseline value, as linear regression analysis revealed no correlation between the relative change in Gj and its initial value (slope = −2.8, R² = 0.261; n = 54 directions; data not shown).

**Figure 3.**
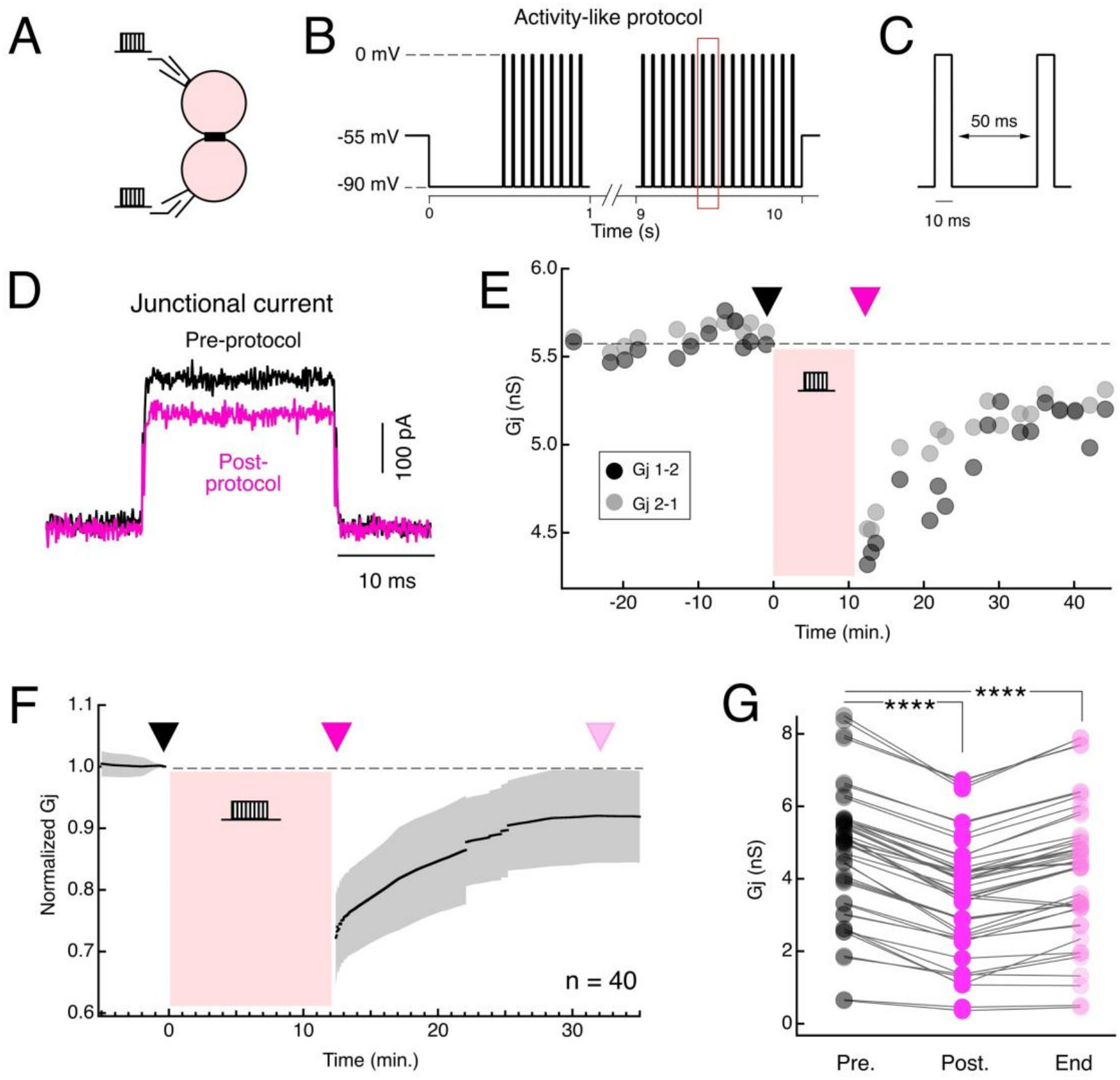
Voltage clamp protocols resembling synchronic trains of activation induces a transient depression of the gap junction conductance. **(A)** Scheme of the experimental configuration. **(B)** Activity-like voltage clamp protocols employed. **(C)** The boxed area in B is illustrated at an expanded temporal scale. **(D)** Voltage clamp recording from a pair of electrically coupled MesV neurons during the application of a hyperpolarizing step-like voltage command of 50 mV in one cell while the membrane potential of the other cell was held constant, showing the membrane current response elicited in the non-stepped neuron, corresponding to the junctional current before (black trace) and after the application of the activity-like protocol (pink trace). **(E)** From recordings like those depicted in (Fig. 1 D) in which the junctional current (Ij) was recorded, the junctional conductance (Gj) was estimated from relations of Ij vs. Vj (Fig. 1 E) and plotted as a function of time in both directions (Gj 1-2 and Gj 2-1), before and after the application of the activity-like protocol (pink area). Downward arrowheads indicate the timing of Gj values corresponding to the traces shown in (D). **(F)** Average plot of the normalized Gj as a function of time for the population of recorded directions (n = 40 directions, N = 19 animals) from experiments like those depicted in (E). Individual Gj values were linearly interpolated to a common time-grid (Delta t = 0.01 min.) in order to compute population average and corresponding SD values. Gj values were normalized to their corresponding pre-protocol values. **(G)** Gj values for the population of assessed directions before (Pre.) and immediately after (Post.) the application of the activity-like protocol, and 20 min. after it has been finished (End) (Pre.: 4.73 ± 1.78 nS [SD]; Post.: 3.54 ± 1.58 nS [SD]; End: 4.2 ± 1.82 nS [SD]; n = 48 directions, N = 20 animals; Pre. vs. Post.: p = 1.99 × 10^−24^, paired two-tailed t-test; Pre. vs. End: p = 3.67 × 10^−10^, paired two-tailed t-test). Shaded area in (F) represents SD. Color code of downward arrowheads in (F) correspond to symbols in (G).

**Supplementary Figure 2.**
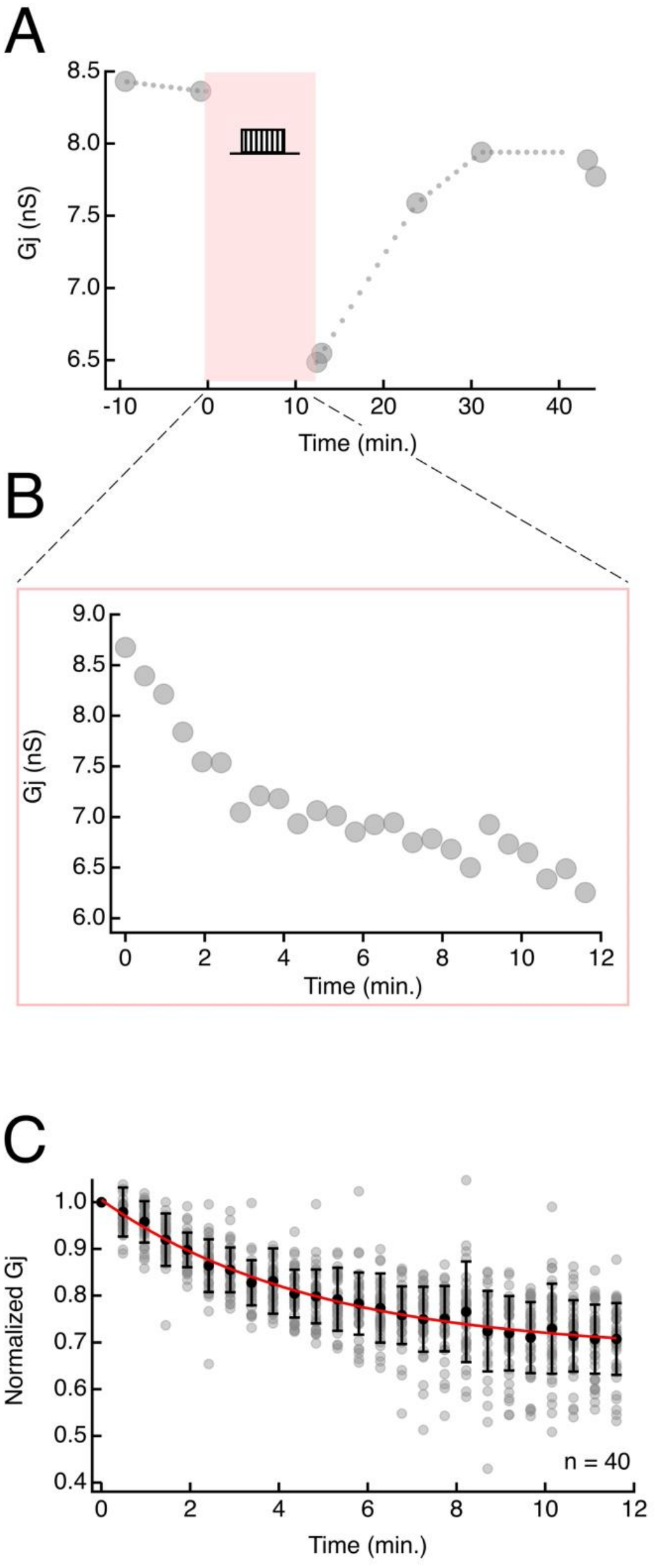
Time course of Gj during the activity-like protocol. **(A)** Gj plotted as a function of time in one direction of a representative pair of coupled MesV neurons before and after application of the activity-like protocol (pink area). **(B)** Gj plotted as a function of time for the same direction as in (A) during the activity-like protocol. **(C)** Normalized Gj plotted as a function of time for the population of recorded directions during the activity-like protocol. Gj values were normalized to their corresponding pre-protocol values. Grey symbols indicate individual data points, and black symbols indicate population averages. The population average was fitted with an exponential function (red trace; time constant: 4.8 min, asymptote: 0.68). Vertical bars denote SD.

To determine the contribution of each neuron within a coupled pair to the induction of activity-dependent modulation of Gj, voltage commands were applied to only one neuron while the membrane potential of its partner was held constant at −55 mV (unilateral protocols). These experiments showed that unilateral stimulation was sufficient to induce a significant reduction in Gj (Pre.: 3.24 ± 1.37 nS [SD]; Post.: 2.81 ± 1.28 nS [SD]; n = 22 directions, N = 6 animals; p = 8.74 × 10⁻⁹, paired two-tailed t-test) (**Fig. 4 A**), although the magnitude of the effect was smaller (∼50%) than that observed with bilateral protocols. Consistently, the percentage reduction in Gj relative to pre-protocol values averaged 28.34 ± 10.96% [SD] (n = 54 directions, N = 22 animals) for bilateral stimulation and 14.65 ± 9.02% [SD] (n = 22 directions, N = 6 animals) for unilateral stimulation (p = 9.86 × 10⁻⁷, unpaired two-tailed t-test) (**Fig. 4 B**). Notably, doubling the reduction observed under unilateral conditions yielded a value (29.29 ± 18.04% [SD]) that was not significantly different from that obtained with bilateral stimulation (p = 0.82; unpaired two-tailed t-tests), indicating an approximately additive contribution of each cell to the induction of modulation (**Fig. 4 B**). On the other hand, unilateral stimulation did not induce rectification of Gj, as indicated by the directionality ratio (Gj Cell 1→Cell 2 / Gj Cell 2→Cell 1), which remained unchanged before and after the protocol (Pre.: 1 ± 0.035 [SD]; Post.: 1 ± 0.034 [SD]; n = 11 pairs, N = 6 animals; p = 0.9, paired two-tailed t-test) (**Fig. 4 C**). In a separate set of experiments, a second application of the bilateral activity-like protocol, delivered after Gj had largely recovered toward baseline (30-40 min following the first protocol), produced a greater reduction in conductance (**Fig. 4 D**). The reduction in Gj increased from 19.22 ± 11.09% [SD] after the first stimulation to 27.76 ± 11.63% [SD] after the second (n = 14 directions, N = 7 animals; p = 1.2 x 10^−3^, paired two-tailed t-test) (**Fig. 4 E**). Altogether, these results indicate that activity-dependent modulation of electrical coupling in MesV neurons is driven by contributions from both cells within a pair, follows an approximately additive rule, and can be enhanced by repeated activation. Foremost, in vivo-like patterns of activity are able to induce modulatory changes of Gj. This form of plasticity of electrical transmission between MesV neurons comprises both short- and long-lasting components, and may therefore contribute to the broad heterogeneity of functional states observed across electrical synapses in this network.

**Figure 4.**
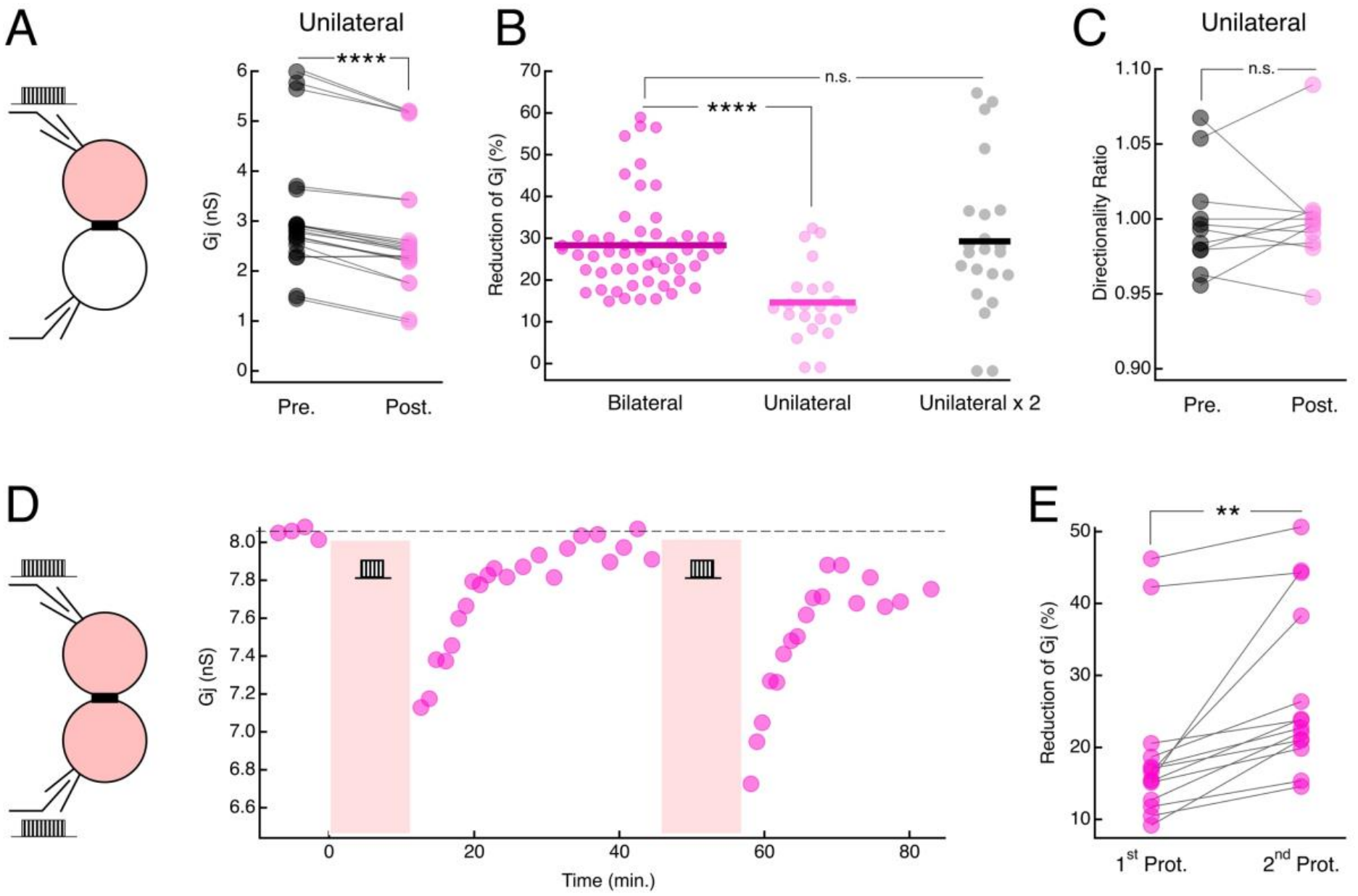
Activity-dependent modulation of Gj is side-additive and cumulative across successive protocols. **(A)** Scheme of the experimental configuration (left) and Gj values for the population of tested directions measured before (Pre.) and after (Post.) unilateral application of the activity-like protocol to one cell of the pair (Pre.: 3.24 ± 1.37 nS [SD]; Post.: 2.81 ± 1.28 nS [SD]; n = 22 directions, N = 6 animals; p = 8.74 × 10⁻⁹, paired two-tailed t-test) (right). **(B)** Percentage reduction of Gj relative to control values after bilateral and unilateral applications of the activity-like protocol. For comparison, Gj reductions from unilateral application multiplied by two are also shown (Bilateral: 28.34 ± 10.96% [SD], n = 54 directions, N = 22 animals; Unilateral: 14.65 ± 9.02% [SD], n = 22 directions, N = 6 animals; Unilateral × 2: 29.29 ± 18.04% [SD], n = 22 directions, N = 6 animals; Bilateral vs. Unilateral: p = 9.86 × 10⁻⁷; Bilateral vs. Unilateral × 2: p = 0.82; unpaired two-tailed t-tests). Horizontal bars denote population means. **(C)** Directionality ratio, calculated as Gj in the Cell 1→Cell 2 direction divided by its value in the opposite direction, before (Pre.) and after (Post.) unilateral stimulation (Pre.: 1 ± 0.035 [SD]; Post.: 1 ± 0.034 [SD]; n = 11 pairs, N = 6 animals; p = 0.9, paired two-tailed t-test). **(D)** Scheme of the experimental configuration (left) and time course of Gj in an exemplar pair of MesV neurons during sequential application of the activity-like protocol (pink regions) (right). The second protocol was applied ∼40 min after the first, once Gj had nearly returned to baseline. **(E)** Percentage reduction of Gj relative to pre-protocol values after the first and second protocol for the population of tested directions (1^st^ protocol: 19.22 ± 11.09% [SD]; 2^nd^ protocol: 27.76 ± 11.63% [SD]; n = 14 directions, N = 7 animals; p = 1.2 x 10^−3^, paired two-tailed t-test).

### Activity-dependent modulation of gap junction conductance involves intracellular Ca²⁺ signaling

Because activity-dependent changes in Gj were more effectively induced by bilateral than unilateral protocols, this suggests that modulation does not arise from voltage-dependent gating of the gap junction channels themselves. During bilateral protocols, identical voltage commands are applied simultaneously to both neurons, resulting in a near-zero transjunctional voltage. This indicates that changes in the non-junctional membrane potential are critical for the induction of Gj modulation. Therefore, we investigated the intracellular signaling mechanisms linking membrane depolarization to changes in intercellular conductance. To determine whether activity-dependent modulation depends directly on Na⁺ channel activation or instead on subsequent increases in intracellular Ca²⁺ concentration, activity-like protocols were applied under three experimental conditions: in the presence of the Na⁺ channel blocker TTX (0.5 µM), with the fast Ca²⁺ chelator BAPTA (10 mM) included in the recording pipette, or in Ca²⁺-free aCSF. In TTX, Gj decreased from 3.12 ± 1.59 nS [SD] to 2.17 ± 1.14 nS [SD] (n = 16 directions, N = 4 animals; p = 1.6 × 10⁻⁵, paired two-tailed t-test) (**Fig. 5 A**, left). In contrast, in the presence of intracellular BAPTA, Gj decreased from 3.98 ± 2.31 nS [SD] to 3.28 ± 1.85 nS [SD] (n = 22 directions, N = 8 animals; p = 3.73 × 10⁻⁶) (**Fig. 5 A**, middle), and in Ca²⁺-free aCSF from 2.42 ± 1.80 nS [SD] to 2.16 ± 1.61 nS [SD] (n = 12 directions, N = 6 animals; p = 1.2 x 10^−3^) (**Fig. 5 A**, right). Although activity-like protocols induced significant changes in Gj under all conditions, the magnitude of modulation differed markedly. The percentage reduction in Gj relative to pre-protocol values was similar in control and TTX conditions (28.34 ± 10.96% [SD] vs. 30.5 ± 10.82% [SD]), indicating that Na⁺ channel activation is not required and thus ruling out a circuit-mediated mechanism. In contrast, the reduction was significantly attenuated in the presence of BAPTA (15.99 ± 7.83% [SD]) or in Ca²⁺-free aCSF (11.0 ± 5.39% [SD]). Statistical analysis confirmed these differences (one-way ANOVA: F = 17.57, p < 1 x 10^−5^; post hoc comparisons: Control vs. TTX, p = 0.905; Control vs. BAPTA, p = 1.1 x 10^−3^; Control vs. Ca²⁺-free, p < 10⁻⁵; TTX vs. BAPTA, p = 9 × 10⁻⁵; TTX vs. Ca²⁺-free, p < 10⁻⁵; BAPTA vs. Ca²⁺-free, p = 0.405) (**Fig. 5 B**). Despite the involvement of Ca²⁺, activity-dependent modulation did not require CaMKII or adenylyl cyclase signaling. Application of the activity-like protocol in the presence of the CaMKII inhibitor KN-93 (10 µM) or the adenylyl cyclase inhibitor SQ22536 (1 mM) in the recording pipette did not alter the magnitude of Gj reduction (**Fig. S3 A**). Accordingly, the percentage decrease in Gj under these conditions (KN-93: 28.1 ± 7.14% [SD]; SQ22536: 30.2 ± 8.32% [SD]) was not significantly different from control (Control vs. KN-93, p = 0.910; Control vs. SQ22536, p = 0.579) (**Fig. S3 B**). To test whether an increase in intracellular Ca²⁺ is sufficient to modulate Gj, we exploited the expression of NMDA receptors in MesV neurons (Turman *et al*., 1999), which are highly permeable to Ca²⁺ (Schneggenburger *et al*., 1993). In voltage-clamp recordings (−45 or −55 mV) without activity-like protocols, bath application of NMDA (50–300 µM), alone or with its co-agonist glycine (10 µM), elicited transient inward currents (∼2 min) and produced a moderate but persistent reduction in Gj (**Fig. 5 C**). Across the population, Gj decreased from 2.64 ± 1.48 nS [SD] to 2.45 ± 1.42 nS [SD] (n = 16 directions, N = 5 animals; p = 0.0048) (**Fig. 5 D**).

**Figure 5.**
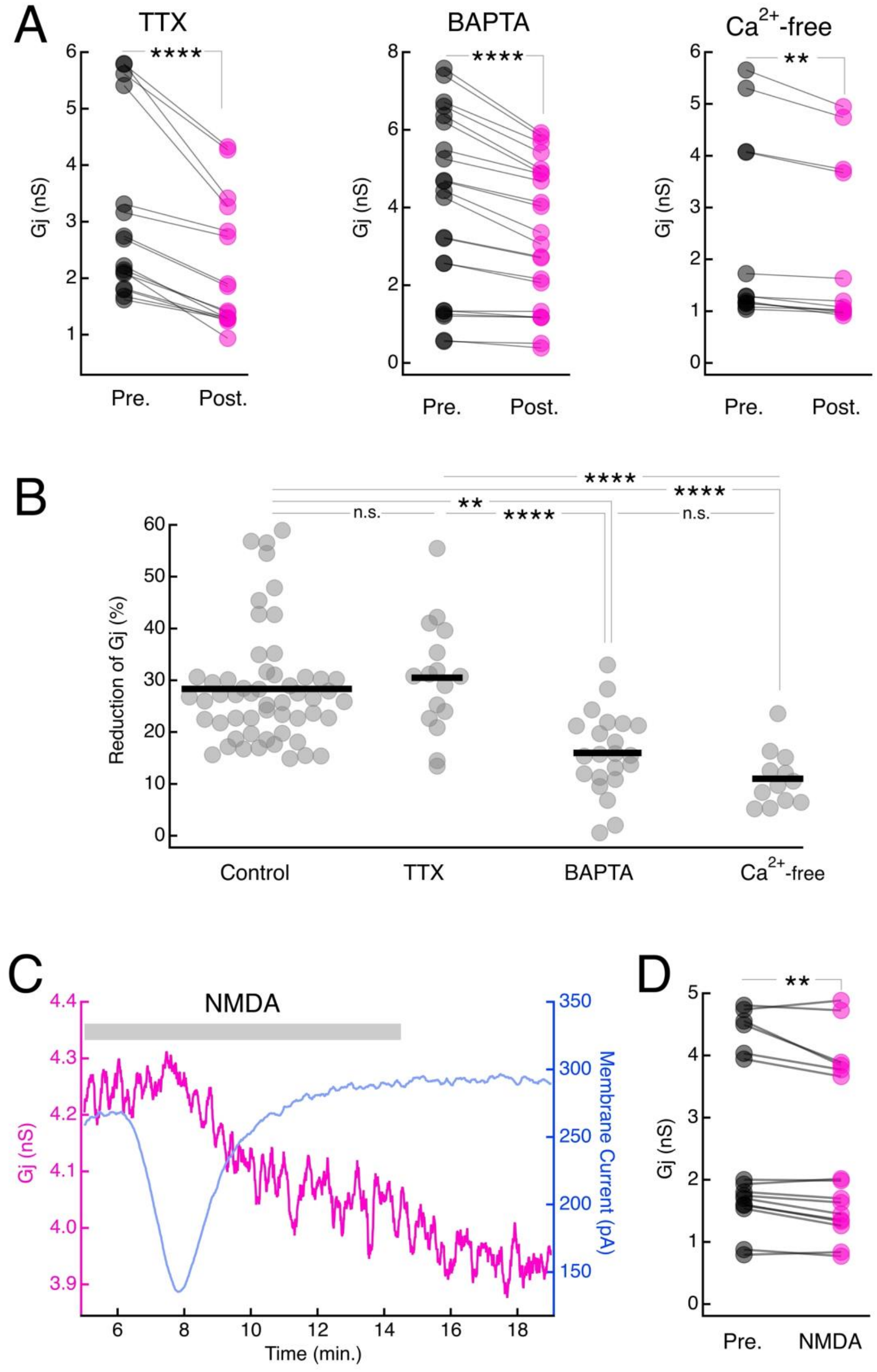
Intracellular Ca²⁺ signaling contributes to the activity-dependent modulation of Gj. **(A)** Gj values for the population of tested directions measured before (Pre.) and after (Post.) the activity-like protocol under three conditions: in the presence of TTX (0.5 µM) in the aCSF (Pre.: 3.12 ± 1.59 nS [SD]; Post.: 2.17 ± 1.14 nS [SD]; n = 16 directions, N = 4 animals; p = 1.6 × 10⁻⁵, paired two-tailed t-test); with BAPTA (10 mM) included in the recording pipette (Pre.: 3.98 ± 2.31 nS [SD]; Post.: 3.28 ± 1.85 nS [SD]; n = 22 directions, N = 8 animals; p = 3.73 × 10⁻⁶, paired two-tailed t-test); and in Ca²⁺-free aCSF (0 Ca²⁺; Pre.: 2.42 ± 1.80 nS [SD]; Post.: 2.16 ± 1.61 nS [SD]; n = 12 directions, N = 6 animals; p = 0.00123, paired two-tailed t-test). **(B)** Percentage reduction of Gj relative to pre-protocol values under control conditions (28.34 ± 10.96% [SD]; n = 54 directions, N = 22 animals; same dataset as Fig. 4 C), in TTX (30.5 ± 10.82% [SD]; n = 16 directions, N = 4 animals), with BAPTA in the pipette (15.99 ± 7.83% [SD]; n = 22 directions, N = 8 animals), and in Ca²⁺-free aCSF (11.0 ± 5.39% [SD]; n = 12 directions, N = 6 animals). One-way ANOVA: F = 17.57, p < 0.00001; post-hoc comparisons: Control vs. TTX, p = 0.90539; Control vs. BAPTA, p = 0.00112; Control vs. 0 Ca²⁺, p < 10⁻⁵; TTX vs. BAPTA, p = 9 × 10⁻⁵; TTX vs. 0 Ca²⁺, p < 10⁻⁵; BAPTA vs. 0 Ca²⁺, p = 0.40533. Horizontal bars denote population means. **(C)** Time course of Gj in one direction of an exemplar pair of MesV neurons during and after NMDA application (300 µM; pink trace, left axis), shown together with the membrane current recorded simultaneously at a holding potential of −45 mV from one neuron of the pair (blue trace, right axis). **(D)** Gj values for the population of tested directions before (Pre.) and after NMDA bath application (NMDA) (Pre.: 2.64 ± 1.48 nS [SD]; NMDA: 2.45 ± 1.42 nS [SD]; n = 16 directions, N = 5 animals; p = 0.0048, paired two-tailed t-test).

**Supplementary Figure 3.**
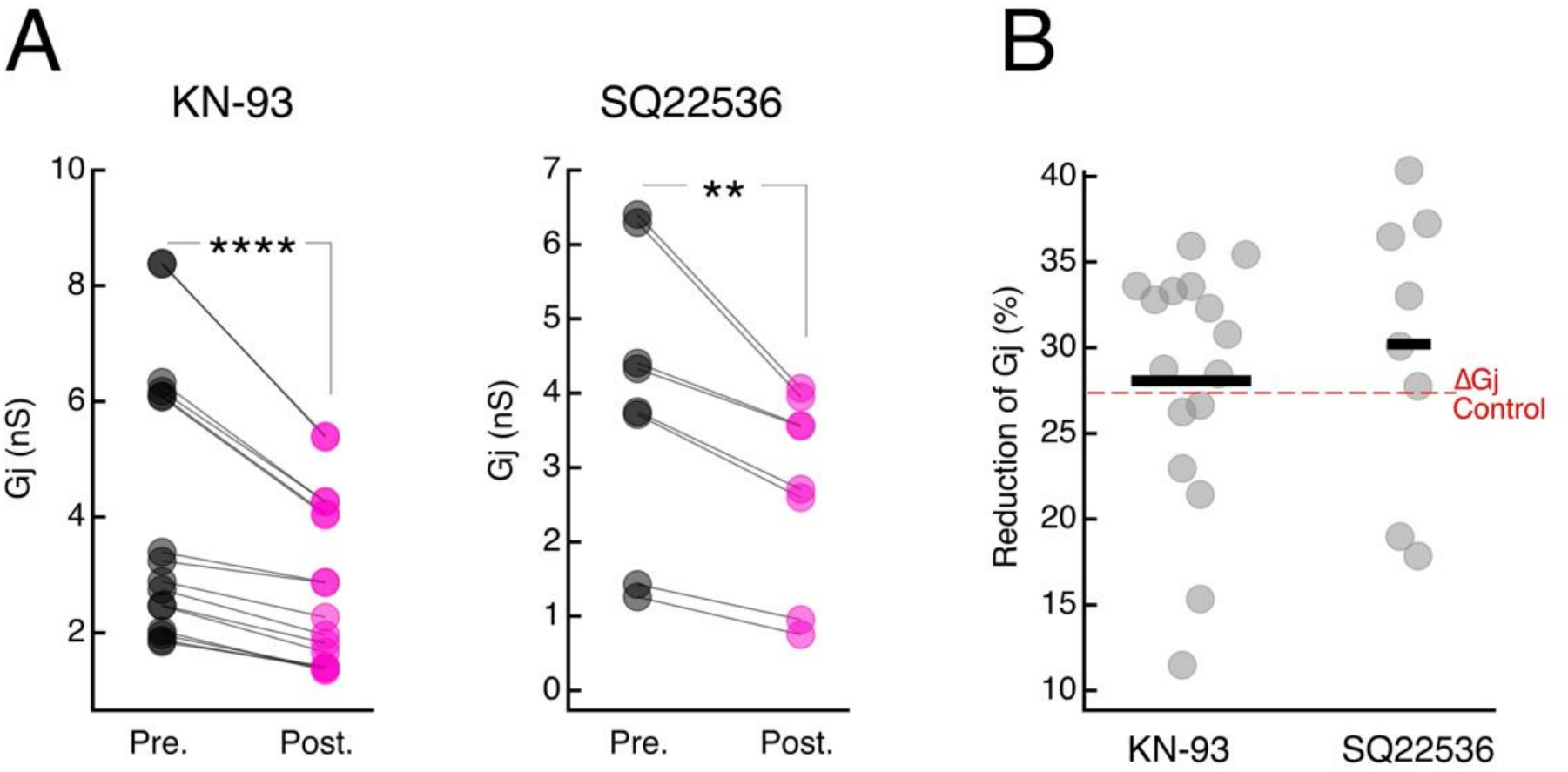
The activity-dependent modulation of Gj does not involve cAMP or CaMKII intracellular pathways. **(A)** Gj values for the population of tested directions measured before (Pre.) and after (Post.) the activity-like protocol in the presence of KN-93 (10 µM) in the recording pipette (left; Pre.: 4.15 ± 2.35 nS [SD]; Post.: 2.90 ± 1.46 nS [SD]; n = 16 directions, N = 4 animals; p = 7.83 × 10⁻⁵, paired two-tailed t-test) or SQ22536 (1 mM) in the recording pipette (right; Pre.: 3.95 ± 1.91 nS [SD]; Post.: 2.77 ± 1.29 nS [SD]; n = 8 directions, N = 3 animals; p = 0.00302, paired two-tailed t-test). **(B)** Percentage reduction of Gj relative to pre-protocol values in the presence of KN-93 (28.1 ± 7.14% [SD]) or SQ22536 (30.2 ± 8.32% [SD]). Horizontal black bars indicate population averages, and the horizontal dashed line denotes the average Gj reduction under control conditions.

The involvement of Ca²⁺ was further examined using fluorescence imaging to monitor intracellular Ca²⁺ dynamics in single cells during activity-like protocols. Whole-cell recordings were performed with pipettes containing the Ca²⁺ indicator Fluo-4 (50 µM), and baseline fluorescence (F₀) was measured at −55 mV prior to stimulation (**Fig. 6 A, B**). Two complementary approaches were used. First, Ca²⁺ signals were monitored throughout a single train by measuring fluorescence at each pulse (**Fig. 6 C**, Command). Intracellular Ca²⁺ increased progressively, reaching nearly twice baseline levels by the end of the train (ΔF/F₀ = 0.98 ± 0.66 [SD]; n = 42 cells, N = 13 animals). No significant change was observed in the absence of voltage commands (ΔF/F₀ = 0.03 ± 0.05 [SD]; n = 6 cells, N = 3 animals) (**Fig. 6 C**, No Command). Second, to minimize photodamage, fluorescence was measured immediately before and after each of the 25 trains comprising the protocol (**Fig. 6 D**). At the end of the activity-like protocol, ΔF/F₀ reached 2.76 ± 1.45 [SD] (n = 14 cells, N = 5 animals) (**Fig. 6 E**, top). However, a gradual increase in baseline fluorescence was also observed in the absence of stimulation (ΔF/F₀ = 0.59 ± 0.3 [SD]; n = 14 cells, N = 4 animals) (**Fig. 6 E**, bottom), likely reflecting equilibration of the indicator. After correcting for this effect by subtracting baseline traces, activity-dependent stimulation produced a net ΔF/F₀ increase of 2.17 (**Fig. 6 F**), corresponding to a more than threefold rise in intracellular Ca²⁺ levels relative to baseline. Together, these results demonstrate that activity-like protocols elicit substantial increases in intracellular Ca²⁺ concentration, and that this rise is necessary for the full expression of the activity-dependent modulation of gap junction conductance between MesV neurons. Furthermore, an increase in intracellular Ca²⁺ concentration is sufficient to induce a reduction in Gj, even in the absence of activity-like stimulation.

**Figure 6.**
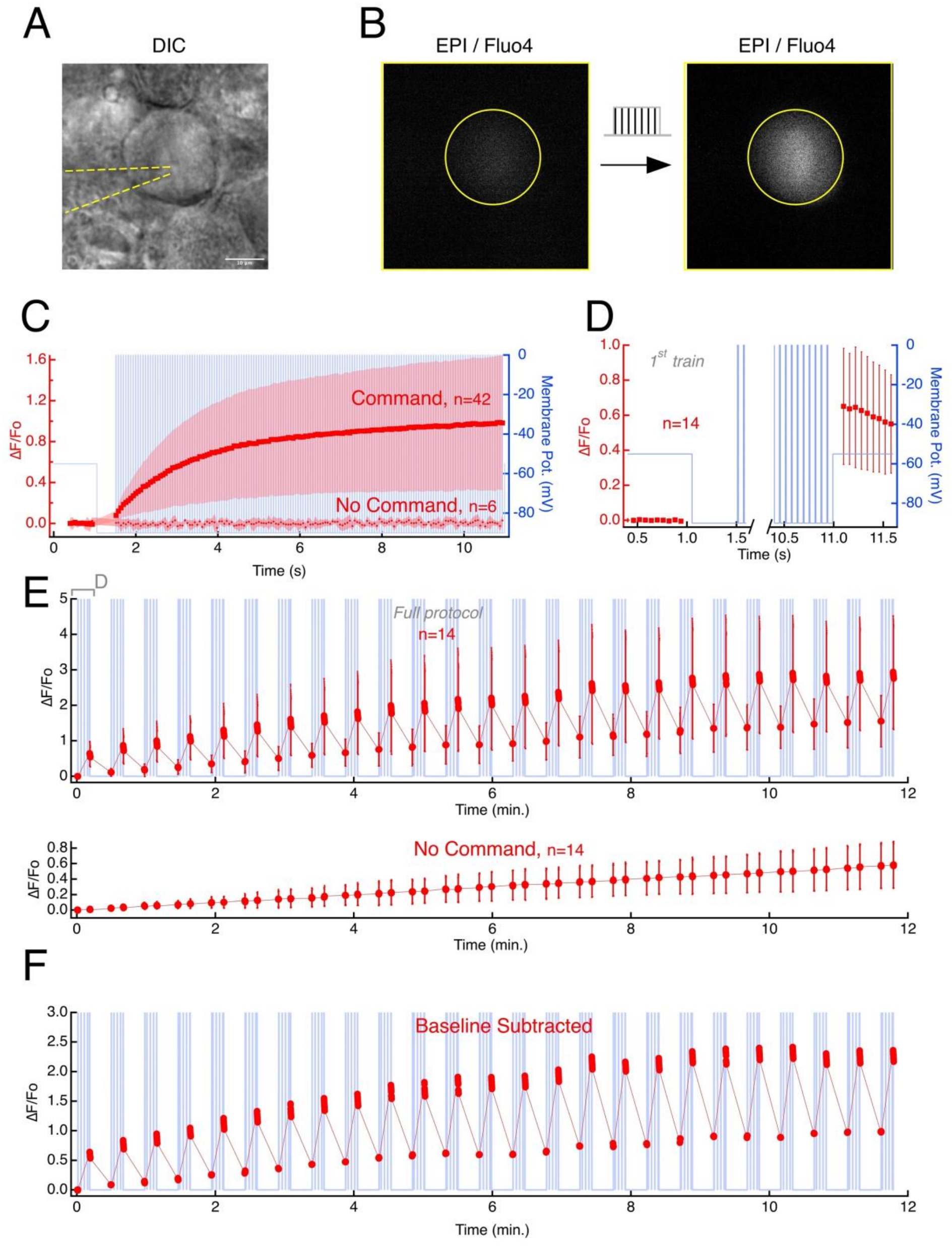
Intracellular Ca²⁺ concentration increases during activity patterns that induce modulation of Gj. **(A)** IR-DIC image of a MesV neuron during whole-cell recording with a pipette containing Fluo-4 (50 µM) schematically represented by yellow dashed lines. **(B)** Epifluorescence images of the same field of view as in (A), showing the Fluo-4–loaded neuron before (left) and at the end of the activity-like protocol (right). The circled region indicates the ROI. **(C)** Average change in Fluo-4 fluorescence (red symbols; left axis) and voltage command (blue trace; right axis) plotted as a function of time during a single train of the activity-like protocol (Command) for the population of recorded neurons (n = 42 cells, N = 13 animals). The corresponding average fluorescence change during the same time interval without the voltage command (No Command) is also shown (n = 6 cells, N = 3 animals). Light red shading indicates SD. **(D)** Change in Fluo-4 fluorescence (red symbols; left axis) plotted as a function of time before and immediately after the first train of the activity-like protocol (blue trace; right axis). **(E)** Average change in Fluo-4 fluorescence (red symbols) as a function of time throughout the whole activity-like protocol (n = 14 cells, N = 5 animals) (top) and during the same time lapse without any voltage command (n = 14 cells, N = 4 animals) (bottom). Vertical bars denote SD. **(F)** Activity-related change in Fluo-4 fluorescence obtained by subtracting the average fluorescence change without command (bottom trace in E) from that observed during the activity-like protocol (top trace in E). The blue trace in (E) and (F) schematizes the voltage commands used in the activity-like protocol.

### The H-current and the Na⁺/K⁺-ATPase contribute to activity-dependent modulation of gap junction conductance

The observation that activity-dependent modulation of Gj was reduced, but not abolished, in the presence of intracellular BAPTA or in Ca²⁺-free aCSF suggests the contribution of a Ca²⁺-independent mechanism to this phenomenon. In addition to Na⁺ and Ca²⁺ currents, activity-like protocols strongly activate the hyperpolarization-activated current (Ih), mediated by HCN channels. MesV neurons from rats express HCN1 and HCN2 subunits (Notomi & Shigemoto, 2004), which underlie a mixed cationic current (primarily Na⁺ and K⁺) with a half-activation voltage near −88 mV under our recording conditions (Davoine & Curti, 2019). Consistently, in mouse MesV neurons, voltage-clamp recordings revealed that steps negative to −60 mV evoked a slow, sustained inward current (**Fig. 7 A**). The steady-state conductance of this current was well fitted by a Boltzmann function, with a half-activation voltage between −75 and −80 mV and maximal conductance near −110 mV (**Fig. 7 B**). At membrane potentials close to −90 mV—corresponding to the most hyperpolarized levels reached during activity-like protocols—Ih activation produced a substantial increase in membrane conductance, which was largely suppressed by extracellular Cs⁺ (5 mM) (**Fig. 7 B, C**). To test whether Ih contributes to activity-dependent modulation of Gj, the stimulation protocol was applied in the presence of Cs⁺ (5 mM). Under these conditions, Gj decreased from 6.05 ± 1.48 nS [SD] to 5.04 ± 1.46 nS [SD] (n = 14 directions, N = 6 animals; p = 7.84 × 10⁻⁶, paired two-tailed t-test) (**Fig. 7 D**). Although this reduction remained significant, its magnitude was markedly smaller than in control conditions (17.34 ± 8.72% [SD] vs. 28.34 ± 10.96% [SD]; p = 0.00054, unpaired two-tailed t-test). Similar results were obtained when the selective Ih blocker ZD7288 (100 µM) was included in the recording pipette. In this case, Gj decreased from 2.98 ± 1.37 [SD] to 2.48 ± 1.04 nS [SD] (n = 12 directions, N = 5 animals; p = 0.00056), corresponding to a reduction of 14.75 ± 6.16% [SD]. To determine whether the contribution of Ih is mediated by intracellular Ca²⁺ signaling, we tested for occlusion between the effects of ZD7288 and BAPTA. Co-application of ZD7288 (100 µM) and BAPTA (10 mM) in the recording pipette resulted in a further attenuation of activity-dependent modulation. Under these conditions, Gj decreased from 4.24 ± 2.95 nS [SD] to 3.97 ± 2.77 nS [SD] (n = 22 directions, N = 6 animals; p = 6.51 × 10⁻⁵) (**Fig. 7 D**), corresponding to a reduction of 6.22 ± 5.97% [SD]. The additive effect of ZD7288 and BAPTA indicates a lack of occlusion, suggesting that Ih contributes to Gj modulation, at least in part, through a Ca²⁺-independent mechanism. Bidirectional interactions between Ih and the Na⁺/K⁺-ATPase have been described in MesV neurons (Kang *et al*., 2004) and in hippocampal interneurons (Roth & Hu, 2020). Under our recording conditions, the K⁺ equilibrium potential (∼-93 mV) implies that inward current through HCN channels is predominantly carried by Na⁺, which could stimulate Na⁺/K⁺-ATPase activity. Increased ATPase activity leads to ATP hydrolysis, releasing Mg²⁺ from MgATP complexes and thereby increasing cytosolic free Mg²⁺ (Kühlbrandt, 2004), a factor known to promote closure of Cx36 gap junction channels (Palacios-Prado *et al*., 2013, 2014). To test the involvement of the Na⁺/K⁺-ATPase, we applied its inhibitor ouabain (50 µM). The holding current required to maintain membrane potential between −50 and −55 mV shifted from 97.03 ± 111.88 pA [SD] to −6.54 ± 160.2 pA [SD] after 15 min of ouabain exposure (n = 14 cells, N = 5 animals; p = 0.000504, paired two-tailed t-test), corresponding to an estimated depolarization of ∼6 mV, consistent with pump inhibition.

**Figure 7.**
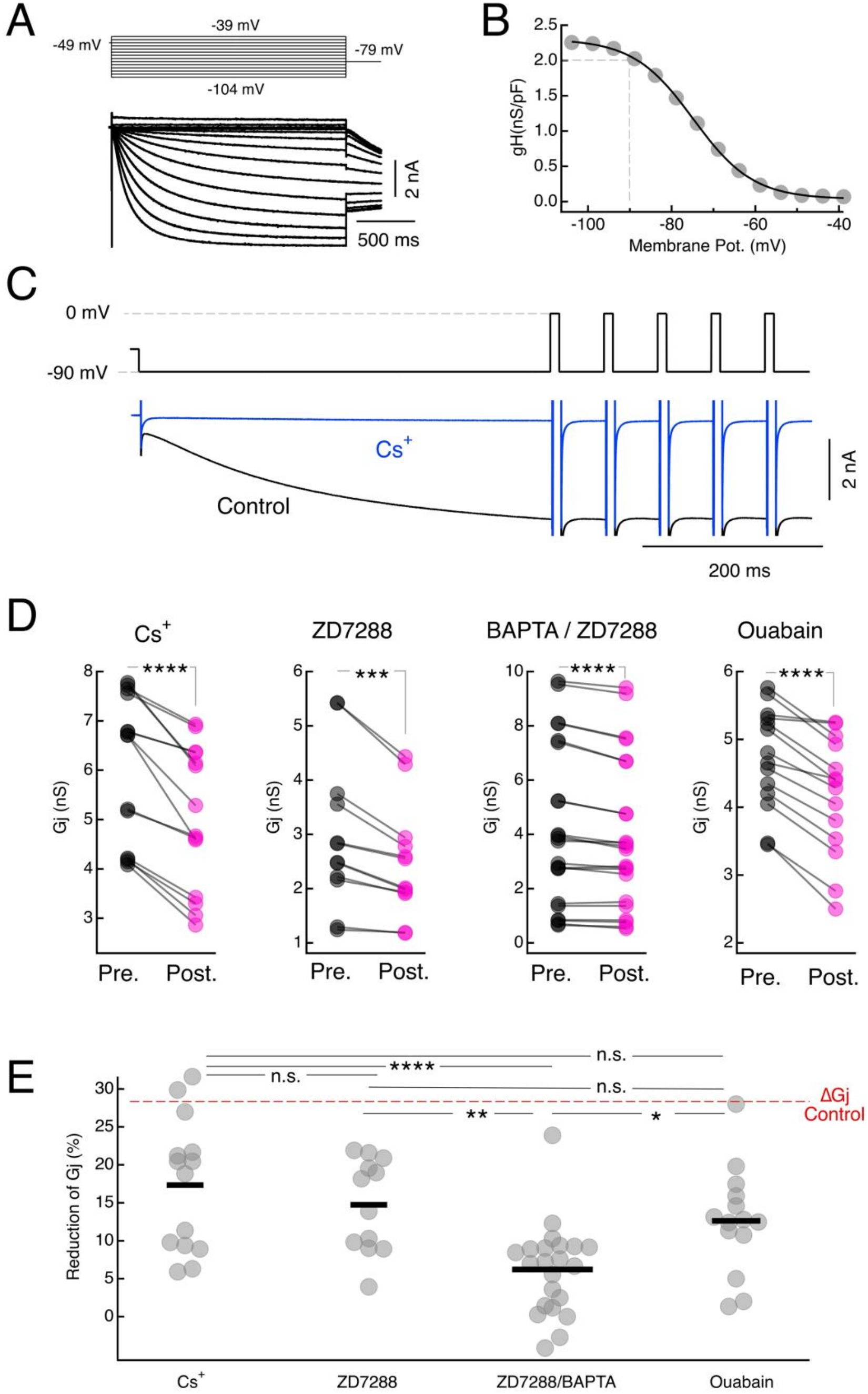
The Ih current and the Na⁺/K⁺-ATPase contribute to the activity-dependent modulation of Gj. **(A)** Superimposed voltage-clamp commands consisting of a series of steps from –104 to –39 mV (5 mV increments) from a holding potential of –49 mV, followed by a test pulse to –79 mV (top), and corresponding evoked membrane current traces illustrating Ih activation (bottom). **(B)** Steady-state conductance normalized by the cell’s capacitance during the test pulse plotted against the preceding voltage step (grey symbols), with data fitted to a Boltzmann function (black trace). The vertical dashed line marks the most hyperpolarized membrane voltage reached during the activity-like protocol, and the horizontal dashed line marks the corresponding conductance. **(C)** Initial portion of the activity-like command waveform (top) and the corresponding membrane currents (bottom) recorded under control conditions (black trace) and in the presence of extracellular Cs⁺ (5 mM; blue trace). **(D)** Gj values for the population of tested directions measured before (Pre.) and after (Post.) the activity-like protocol under four conditions: Cs⁺ (5 mM) in the aCSF (Pre.: 6.05 ± 1.48 nS [SD]; Post.: 5.04 ± 1.46 nS [SD]; n = 14 directions, N = 6 animals; p = 7.84 × 10⁻⁶, paired two-tailed t-test); ZD7288 (100 µM) in the recording pipette (Pre.: 2.98 ± 1.37 nS [SD]; Post.: 2.48 ± 1.04 nS [SD]; n = 12 directions, N = 5 animals; p = 0.00056, paired two-tailed t-test); BAPTA (10 mM) + ZD7288 (100 µM) in the pipette (Pre.: 4.24 ± 2.95 nS [SD]; Post.: 3.97 ± 2.77 nS [SD]; n = 22 directions, N = 6 animals; p = 6.51 × 10⁻^5^, paired two-tailed t-test); and ouabain (50 µM) in the aCSF (Pre.: 4.72 ± 0.75 nS [SD]; Post.: 4.15 ± 0.87 nS [SD]; n = 14 directions, N = 5 animals; p = 1.91 × 10⁻⁶, paired two-tailed t-test). **(E)** Percentage reduction of Gj relative to pre-protocol values for the same experimental conditions: Cs⁺ (17.34 ± 8.72% [SD]); ZD7288 (14.75 ± 6.16% [SD]); BAPTA + ZD7288 (6.22 ± 5.97% [SD]); and ouabain (12.65 ± 6.96% [SD]). One-way ANOVA: F = 8.5373, p = 8.7 × 10⁻^5^; post-hoc comparisons: Cs⁺ vs. ZD7288, p = 0.777505; Cs⁺ vs. ZD7288 + BAPTA, p = 9.7 × 10⁻^5^; Cs⁺ vs. ouabain, p = 0.286522; ZD7288 vs. ZD7288 + BAPTA, p = 0.005976; ZD7288 vs. ouabain, p = 0.866375; ZD7288 + BAPTA vs. ouabain, p = 0.042441. Horizontal bars indicate population means, and the horizontal dashed line denotes the average Gj reduction under control conditions.

In the presence of ouabain, Gj decreased from 4.72 ± 0.75 nS [SD] to 4.15 ± 0.87 nS [SD] following the activity-like protocol (n = 14 directions, N = 5 animals; p = 1.91 × 10⁻⁶) (**Fig. 7 D**), corresponding to a reduction of 12.65 ± 6.96% [SD]. Notably, the magnitude of Gj reduction in ouabain was comparable to that observed with Ih blockade (Cs⁺ or ZD7288), suggesting that these manipulations target a common pathway. In contrast, combining Ih blockade (ZD7288) with intracellular Ca²⁺ chelation (BAPTA) produced a significantly greater attenuation of modulation, indicating that Ca²⁺-dependent and Ih/Na⁺/K⁺-ATPase–dependent mechanisms act in parallel. Consistent with this interpretation, one-way ANOVA revealed significant differences among groups (F = 8.54, p = 8.7 × 10⁻⁵), with no differences between Cs⁺, ZD7288, and ouabain conditions, but a significant reduction in the ZD7288 + BAPTA condition relative to each of these (post hoc comparisons detailed in legend of **Fig. 7 E**). Together, these results indicate that, in addition to elevations in intracellular Ca²⁺, activity-dependent modulation of Gj involves activation of Ih and subsequent Na⁺ influx–dependent stimulation of Na⁺/K⁺-ATPase activity, revealing the coexistence of Ca²⁺-dependent and Ca²⁺-independent pathways regulating electrical synapses in MesV neurons.

### Activity-like protocols induce an increase in intracellular free Mg²⁺

To directly test whether activity-like protocols induce changes in intracellular free Mg²⁺, whole-cell recordings were performed using pipettes containing the fluorescent indicator MagFluo-4 (50 µM), following the same procedure used for Fluo-4 experiments. Because MagFluo-4 binds both Mg²⁺ and Ca²⁺—with higher affinity for Ca²⁺ (K_d_ Ca²⁺ = 22 µM; K_d_ Mg²⁺ = 4.7 mM)—the fast Ca²⁺ chelator BAPTA (10 mM; K_d_ Ca²⁺: 160–700 nM) was included in the pipette solution to isolate Mg²⁺-dependent signals (see Materials and Methods). To validate this approach, fluorescence signals were compared between cells loaded with MagFluo-4 alone and those loaded with MagFluo-4 plus BAPTA. The time course of fluorescence changes during a single train of the activity-like protocol differed markedly between these conditions, suggesting distinct underlying mechanisms (**Fig. S4 A**). At the end of a single train, ΔF/F₀ averaged 0.0239 ± 0.0222 [SD] (n = 33 cells, N = 10 animals) in the presence of BAPTA and 0.0544 ± 0.0319 [SD] (n = 14 cells, N = 3 animals) without BAPTA (p = 0.0042, unpaired two-tailed t-test) (**Fig. S4 B**). This difference is consistent with the interpretation that, in the presence of BAPTA, fluorescence changes predominantly reflect Mg²⁺ dynamics, whereas in its absence they reflect combined Ca²⁺ and Mg²⁺ signals. Supporting this interpretation, subtraction of Mg²⁺-related signals (MagFluo-4 + BAPTA) from combined signals (MagFluo-4 alone) yielded a temporal profile closely resembling that obtained with the Ca²⁺-selective indicator Fluo-4 (**Fig. S4 C**). Furthermore, the relative magnitude of Ca²⁺ signals at the end of a single train of the activity-like protocols estimated using this approach (ΔF/F₀ ≈ 0.039) compared with Fluo-4 measurements (ΔF/F₀ ≈ 0.98) was consistent with the difference in Ca²⁺ affinity between the two indicators (MagFluo-4 K_d_ = 22 µM vs. Fluo-4 K_d_ = 345 nM). Across the full duration of the protocol, fluorescence changes were also larger in MagFluo-4–only recordings than in MagFluo-4 + BAPTA conditions (**Fig. S4 D**), averaging at the end of it 1.13 ± 0.48 [SD] (n = 13 cells, N = 3 animals) and 0.66 ± 0.19 [SD] (n = 16 cells, N = 7 animals) respectively (p = 0.0046, unpaired two-tailed t-test) (**Fig. S4 E**). Although a residual contribution of Ca²⁺ cannot be completely excluded, these results support the use of MagFluo-4 in combination with BAPTA to monitor changes in intracellular free Mg²⁺ under our experimental conditions.

**Supplementary Figure 4.**
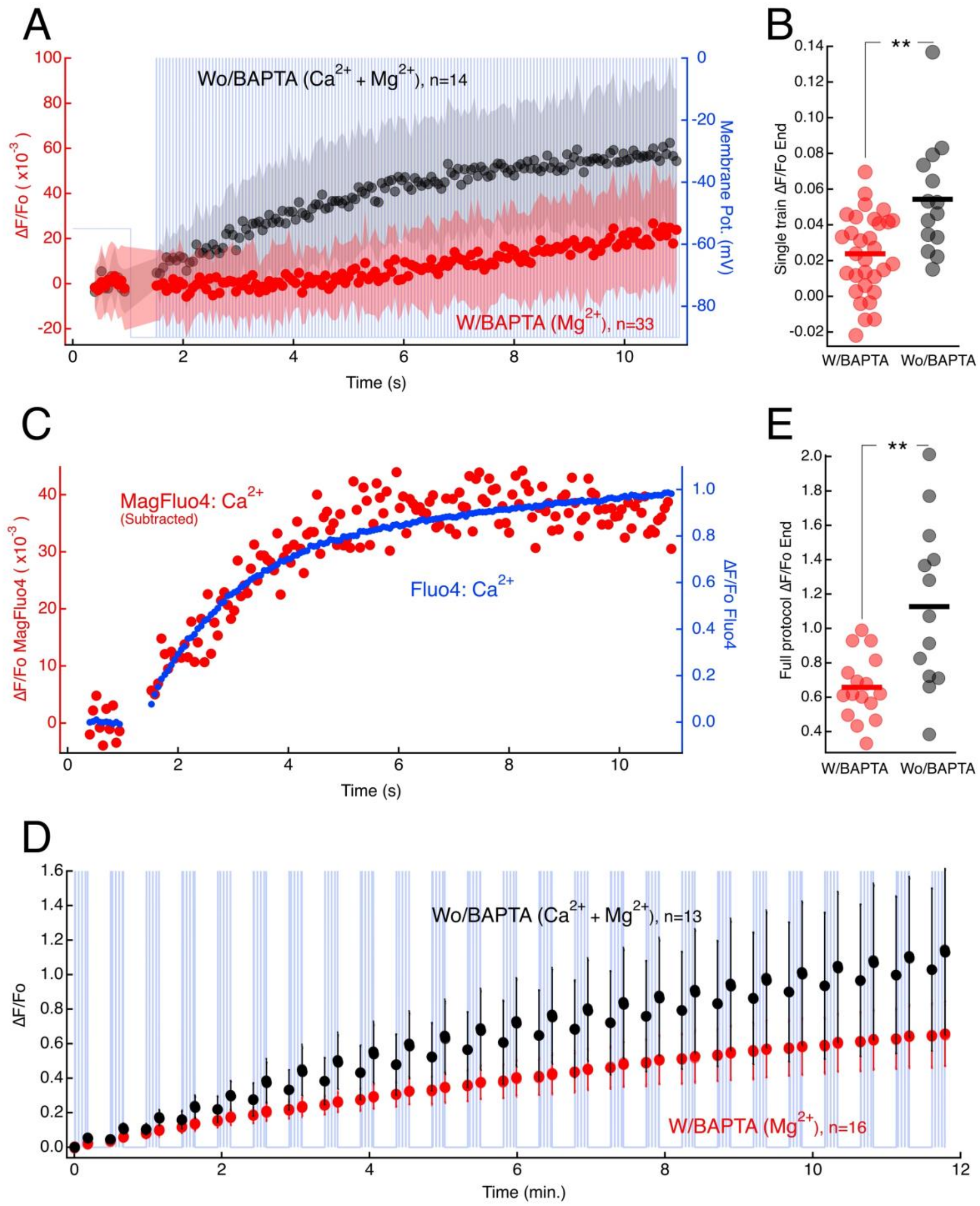
Isolation of Mg²⁺-related MagFluo-4 fluorescence changes. **(A)** Average MagFluo-4 fluorescence change (left axis) recorded with BAPTA (10 mM) in the pipette (red symbols; same data as in Fig. 8 A, Control) and without BAPTA (black symbols), plotted together with the voltage command (blue trace; right axis) during a single train of the activity-like protocol across the population of recorded neurons. Shaded areas indicate SD. **(B)** MagFluo-4 fluorescence change measured at the end of a single train of the activity-like protocol with BAPTA (10 mM; W/BAPTA; same data as shown in Fig. 8 B, Control) or without BAPTA (Wo/BAPTA) in the pipette (W/BAPTA: 0.0239 ± 0.0222 [SD], n = 33 cells, N = 10 animals; Wo/BAPTA: 0.0544 ± 0.0319 [SD], n = 14 cells, N = 3 animals; p = 0.0042, unpaired two-tailed t-test). **(C)** Superimposed traces showing the Ca²⁺-related component of the MagFluo-4 signal (red symbols, left axis) and the Fluo-4 fluorescence change (blue symbols, right axis; same data as in Fig. 6 C) during a single train of the activity-like protocol. The Ca²⁺-related MagFluo-4 change was obtained by subtracting the average MagFluo-4 signal in the presence of BAPTA (W/BAPTA in A; Mg²⁺ only) from the signal recorded without BAPTA (Wo/BAPTA in A; Ca²⁺ + Mg²⁺). **(D)** Average MagFluo-4 fluorescence change over time during the activity-like protocol with (W/BAPTA; red symbols; same data as in the bottom panel of Fig. 8 C, Control) or without BAPTA (Wo/BAPTA; black symbols). Vertical bars denote SD; the blue trace represents a schematic of the activity-like voltage command. **(E)** MagFluo-4 fluorescence change at the end of the activity-like protocol with (W/BAPTA; same data as in Fig. 8 D, Control) or without BAPTA (Wo/BAPTA) in the pipette (W/BAPTA: 0.66 ± 0.19 [SD], n = 16 cells, N = 7 animals; Wo/BAPTA: 1.13 ± 0.48 [SD], n = 13 cells, N = 3 animals; p = 0.0046, unpaired two-tailed t-test). Horizontal bars in (B) and (E) indicate population averages.

Using this approach, intracellular Mg²⁺ dynamics were monitored during activity-like protocols. Mg²⁺-related fluorescence exhibited a progressive increase during a single train under control conditions, which was markedly reduced in the presence of the Na⁺/K⁺-ATPase inhibitor ouabain (50 µM) (**Fig. 8 A**). Accordingly, ΔF/F₀ at the end of a single train was significantly higher in control than in ouabain (0.0239 ± 0.0222 [SD] vs. 0.0023 ± 0.0078 [SD]; n = 33 vs. 13 cells; p = 1.46 × 10⁻⁵) (**Fig. 8 B**). Similarly, fluorescence measurements throughout the full protocol revealed a gradual accumulation of intracellular Mg²⁺ that was significantly attenuated by ouabain (**Fig. 8 C**, top). At the end of the protocol, ΔF/F₀ averaged 0.66 ± 0.19 [SD] in control (n = 16 cells, N = 7 animals) and 0.37 ± 0.12 [SD] in ouabain (n = 13 cells, N = 6 animals; p = 3.2 × 10⁻⁵) (**Fig. 8 D**). As observed in Ca²⁺ imaging experiments, a gradual increase in baseline fluorescence was also detected in the absence of stimulation (**Fig. 8 C**, bottom). After correcting for this effect, activity-like protocols produced a final net ΔF/F₀ increase of 0.38 in control and 0.09 in ouabain (**Fig. 8 E**). Together, these results indicate that activity-like protocols induce an increase in intracellular free Mg²⁺, which depends on Na⁺/K⁺-ATPase activity. This Mg²⁺ accumulation may contribute to the activity-dependent modulation of gap junction conductance between MesV neurons.

**Figure 8.**
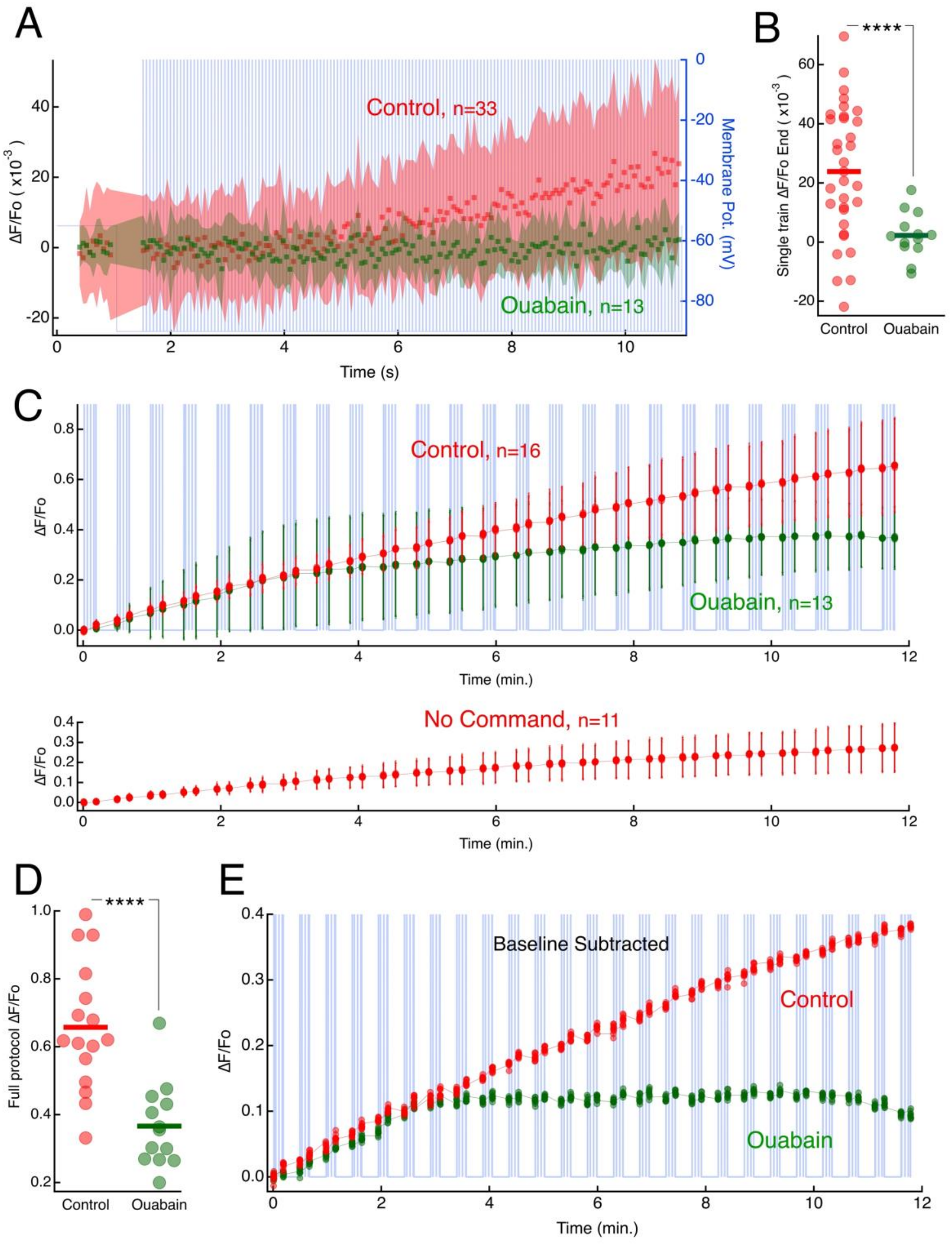
Intracellular Mg²⁺ concentration increases during activity patterns that induce modulation of Gj. **(A)** Average change in MagFluo-4 fluorescence (left axis) under control conditions (red symbols) and in the presence of ouabain (50 µM) in the aCSF (green symbols), plotted together with the voltage command (blue trace; right axis) during a single train of the activity-like protocol for the population of recorded neurons. Pipettes contained MagFluo-4 (50 µM) and BAPTA (10 mM). Shaded regions denote SD. **(B)** MagFluo-4 fluorescence change at the end of single trains of the activity-like protocol under control conditions and in the presence of ouabain (Control: 0.0239 ± 0.0222 [SD], n = 33 cells, N = 10 animals; Ouabain: 0.0023 ± 0.0078 [SD], n = 13 cells, N = 4 animals; p = 1.46 × 10⁻⁵, unpaired two-tailed t-test). **(C)** Top: Average fluorescence change under control conditions (red symbols) and during ouabain (50 µM) application (green symbols) over time during the activity-like protocol. Bottom: Average MagFluo-4 fluorescence change over time under control conditions without any voltage command. Vertical bars denote SD. **(D)** MagFluo-4 fluorescence change at the end of the activity-like protocol under control conditions and in the presence of ouabain (Control: 0.66 ± 0.19 [SD], n = 16 cells, N = 7 animals; Ouabain: 0.37 ± 0.12 [SD], n = 13 cells, N = 6 animals; p = 3.2 × 10⁻⁵, unpaired two-tailed t-test). **(E)** Activity-related MagFluo-4 fluorescence change obtained by subtracting the average fluorescence change without command (bottom trace in C) from that measured during the activity-like protocol (top traces in C) under control conditions (red symbols) and in the presence of ouabain (green symbols). Horizontal bars in (B) and (D) denote population averages. The blue trace in (C) and (E) schematizes the voltage commands used in the activity-like protocol.

## DISCUSSION

In the present study, we show that in vivo-like patterns of neuronal activity induce robust modulation of electrical synaptic transmission in the mammalian brain. Specifically, repetitive activation of MesV neurons produces a depression of gap junctional conductance that is mediated by both Ca²⁺-dependent and Ca²⁺-independent mechanisms (**Fig. 9**). These two pathways contribute to a similar extent and acted additively to regulate electrical coupling. Moreover, this modulation displayed both short- and long-lasting components and became more pronounced following repeated induction, suggesting that the recent history of network activity can influence the strength of electrical synaptic transmission. Together, these findings provide evidence that activity-dependent plasticity may contribute to the broad range of functional states exhibited by electrical synapses in the MesV nucleus.

**Figure 9.**
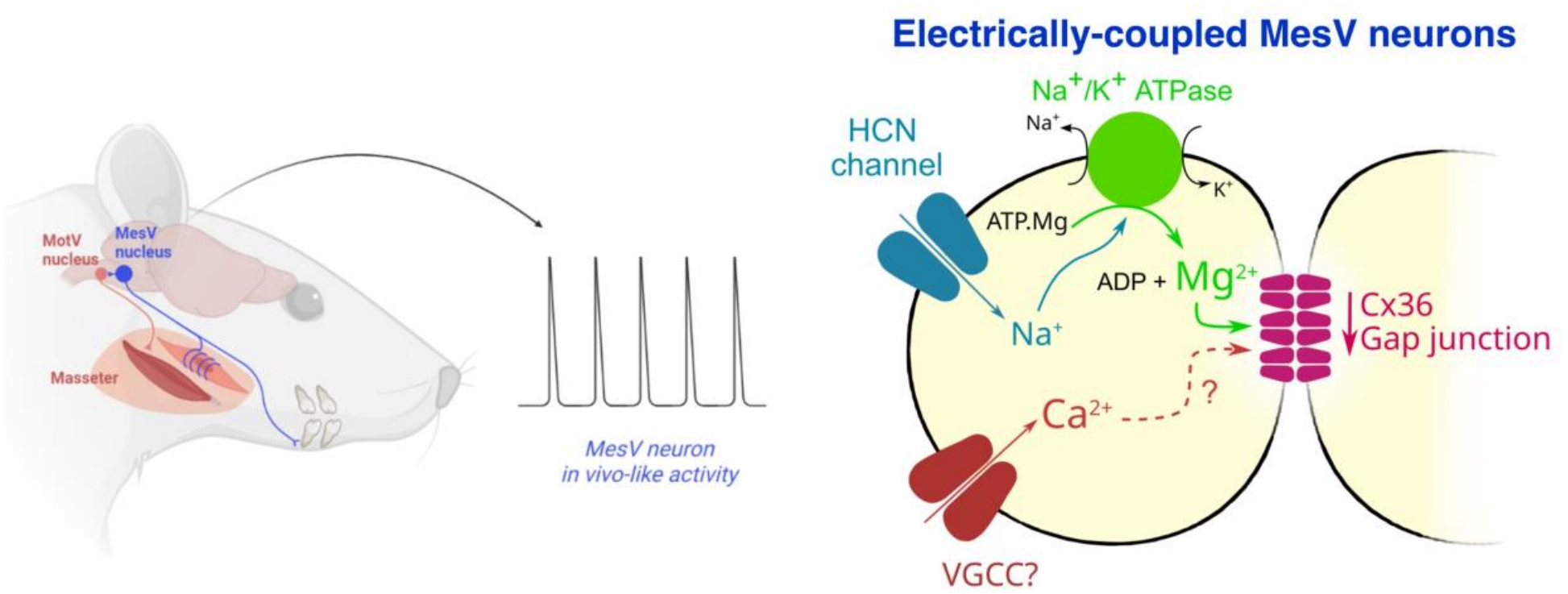
Proposed mechanisms underlying activity-dependent plasticity of electrical synapses between MesV neurons. Left: Schematic representation of the MesV nucleus, which receives sensory information from muscle spindles in the masseter muscle and periodontal ligaments and projects to the motor trigeminal (MotV) nucleus, where masseter motoneurons are located (generated with BioRender; https://BioRender.com). Right: Schematic representation of a pair of electrically coupled MesV neurons illustrating the Ca²⁺-dependent and Ca²⁺-independent intracellular signaling pathways engaged by in vivo-like patterns of activity. The Ca²⁺-dependent pathway likely involves activation of voltage-gated Ca²⁺ channels (VGCCs), whereas the Ca²⁺-independent pathway involves HCN channel activation and its functional coupling to the Na⁺/K⁺-ATPase. Increased Na⁺/K⁺-ATPase activity enhances ATP consumption, thereby promoting the accumulation of intracellular free Mg²⁺, which may in turn facilitate Cx36 gap junction channel closure (see text for further details).

Although activity-dependent modulation of electrical synapses mediated by intracellular Ca²⁺ signaling has been described in both invertebrate and vertebrate systems (Pereda & Faber, 1996; Dargaei *et al*., 2015; Sevetson *et al*., 2017; Welzel & Schuster, 2018; Fricker *et al*., 2020), our results identify an additional mechanism most probably involving intracellular Mg²⁺. To our knowledge, this is the first evidence that activity-dependent plasticity of electrical synapses can be mediated by changes in intracellular free Mg²⁺ concentration. Our data strongly suggest that the Ca²⁺-independent component of modulation relies on a functional interaction between HCN channels and the Na⁺/K⁺-ATPase. Activity-dependent depression of Gj was significantly reduced by blockade of HCN channels with either Cs⁺ or ZD7288, and a comparable attenuation was observed following inhibition of the Na⁺/K⁺-ATPase with ouabain. In parallel, fluorescence imaging experiments demonstrated that the activity-like protocols used to induce modulation were accompanied by a substantial increase in intracellular free Mg²⁺ concentration, which was markedly reduced by ouabain. Taken together, these observations support a model in which Na⁺ influx through HCN channels increases intracellular Na⁺ levels, thereby stimulating Na⁺/K⁺-ATPase activity. Enhanced ATP hydrolysis would then release Mg²⁺ from MgATP complexes, increasing cytosolic free Mg²⁺ concentration and promoting closure of Cx36 channels (**Fig. 9**, right).

The proposed coupling between HCN channels and the Na⁺/K⁺-ATPase is consistent with previous reports in several neuronal types (Kim & von Gersdorff, 2012; Roth & Hu, 2020; Amakhin *et al*., 2025), including MesV neurons (Kang *et al*., 2004; Kawasaki *et al*., 2018). Interestingly, blockade of voltage-gated Na⁺ channels with TTX did not affect activity-dependent modulation of Gj, despite the substantial activation of Na⁺ currents during the stimulation protocols. This observation suggests that Na⁺ influx through voltage-gated Na⁺ channels does not contribute significantly to the signaling pathway underlying modulation. One possibility is that HCN channels-mediated Na⁺ influx produces a more sustained intracellular Na⁺ accumulation and therefore a greater activation of the Na⁺/K⁺-ATPase. Alternatively, and not mutually exclusively, Na⁺ influx through HCN channels may occur within restricted subcellular compartments where Na⁺/K⁺-ATPase molecules are concentrated. MesV neurons possess numerous somatic spines (Liem *et al*., 1991), and both HCN2 subunits and the α3 isoform of the Na⁺/K⁺-ATPase have been reported within these structures (Kang *et al*., 2004). Such a microdomain organization could generate highly localized increases in Na⁺ concentration and thereby selectively enhance ATPase activity.

Our results also provide additional insight into the relative contribution of the different Na⁺/K⁺-ATPase isoforms to activity-dependent modulation. During the full activity-like protocol, the effect of ouabain (50 µM) on Mg^2+^ accumulation became most pronounced approximately 3 min after its onset (**Fig. 8E**). This temporal profile is consistent with differential contributions of the α1 and α3 isoforms of the Na⁺/K⁺-ATPase to intracellular Na⁺ homeostasis. Whereas the α1 isoform is ubiquitously expressed across tissues, the α3 isoform is predominantly restricted to neuronal tissue and has been reported in MesV neurons (Kang *et al*., 2004). These isoforms differ substantially in both their affinity for intracellular Na⁺ and their sensitivity to ouabain. The α1 isoform has approximately threefold higher Na⁺ affinity than α3 (K_0.5_ ∼ 11 mM for α1 vs. K_0.5_ ∼ 28 mM for α3), whereas α3 is considerably more sensitive to ouabain (Kᵢ = 10–200 nM for α3 vs. 50–450 μM for α1) (Dobretsov & Stimers, 2005). Thus, at the beginning of the activity-like protocol, when intracellular Na⁺ accumulation is expected to be relatively limited, Na⁺/K⁺-ATPase activity may be dominated by the high-affinity α1 isoform, resulting in a relatively modest effect of ouabain. As the protocol progresses and intracellular Na⁺ accumulates, recruitment of the lower-affinity α3 isoform may become increasingly important, thereby accounting for the progressively larger effect of ouabain observed after several minutes of sustained activity.

Several observations support the notion that intracellular Mg²⁺ is a physiologically relevant regulator of electrical coupling in MesV neurons. Cx36 channels, which mediate most electrical synapses in the mammalian brain, are strongly inhibited by intracellular Mg²⁺, likely through a direct interaction that stabilizes the closed state of the channel (Palacios-Prado *et al*., 2013, 2014). Furthermore, the estimated free Mg²⁺ concentration under our recording conditions (∼0.28 mM) lies close to the reported EC₅₀ of the Mg²⁺–Gj relationship (∼0.45 mM). Consequently, relatively modest changes in intracellular Mg²⁺ concentration are expected to produce substantial changes in junctional conductance. The Mg²⁺ elevations observed during activity-like protocols therefore fall within a range capable of exerting meaningful effects on electrical transmission.

In contrast to the Ca²⁺-independent pathway, the molecular mechanisms underlying the Ca²⁺-dependent component of modulation remain unresolved. Although buffering intracellular Ca²⁺ or removing extracellular Ca²⁺ markedly reduced activity-dependent depression of Gj, inhibition of either CaMKII or adenylyl cyclase had no detectable effect. These observations indicate that the Ca²⁺-dependent pathway does not require two signaling cascades that have been implicated previously in the regulation of electrical synapses. Future studies will be required to identify the downstream molecular targets responsible for this component of plasticity.

The activity-dependent modulation described here may have important consequences for circuit function. Electrical synapses are now recognized as highly dynamic elements whose interactions with voltage-dependent conductances shape multiple forms of neuronal computation. Depending on the properties of the coupled neurons and the state of the network, electrical synapses can promote synchronization, desynchronization, coincidence detection, rhythm generation, signal amplification, and noise filtering (Bennett & Zukin, 2004; Connors, 2017; Alcamí & Pereda, 2019; Trenholm & Awatramani, 2019; Curti *et al*., 2022). Because the modulation reported here develops over timescales of minutes and exhibits both transient and persistent components, it could provide a mechanism through which ongoing activity dynamically reconfigures the functional connectivity of electrically coupled networks. In the MesV nucleus, where electrical coupling contributes to synchronization and coincidence detection (Curti *et al*., 2012; Dapino *et al*., 2023; Dapino & Curti, 2026), such modulation may substantially alter the computational properties of the network. Similar regulatory mechanisms may operate in other populations of parvalbumin-expressing neurons, including inhibitory interneurons in the hippocampus, neocortex, and cerebellum, which are extensively interconnected by electrical synapses (Meyer *et al*., 2002; Hestrin & Galarreta, 2005; Alcami & Marty, 2013). The ability to regulate electrical coupling may also be relevant under pathological conditions. Abnormally synchronized neuronal activity is a hallmark of several neurological disorders, including epilepsy, where gap junction-mediated electrical coupling has been implicated in seizure generation and maintenance (Perez Velazquez & Carlen, 2000; Gajda *et al*., 2003; Nemani & Binder, 2005; Mylvaganam *et al*., 2014). In this context, activity-dependent depression of electrical coupling may represent a homeostatic mechanism that limits excessive synchronization. By reducing Gj in response to sustained or repetitive activity, electrically coupled networks could dynamically weaken their connectivity and thereby constrain the propagation of aberrant synchronous activity. Conversely, impairment of such regulatory mechanisms could, under pathological conditions, permit excessive electrical coupling and facilitate the emergence or persistence of abnormal network synchrony, including epileptiform activity.

In conclusion, our results demonstrate that in vivo-like patterns of activity induce plasticity of electrical synapses in MesV neurons through the combined action of Ca²⁺-dependent and Ca²⁺-independent signaling pathways. The latter involves activation of HCN channels, stimulation of the Na⁺/K⁺-ATPase, and an increase in intracellular free Mg²⁺ concentration. These findings identify intracellular Mg²⁺ as a previously unrecognized regulator of electrical synaptic transmission and suggest a novel mechanism by which neuronal activity can dynamically reconfigure networks of electrically coupled neurons.

## Acknowledgements

Funding: this work was supported by Agencia Nacional de Investigación e Innovación (ANII), Uruguay (FCE_1_2021_1_166745); Program for the Development of Basic Sciences (PEDECIBA); and Comisión Académica de Posgrado of Universidad de la República, Uruguay.

We thank Pablo Artigas for helpful discussions, and Gonzalo Pizarro for help designing fluorometry experiments and for comments on an earlier version of this manuscript. Disclosure: The authors declare no conflict of interest.

## Notes

### Competing Interest Statement

The authors have declared no competing interest.

